# Mechanism of amyloid-β peptide release from γ-secretase

**DOI:** 10.64898/2026.12.10.772921

**Authors:** Keya Joshi, Michael S. Wolfe, Yinglong Miao

## Abstract

Alzheimer’s disease (AD) is characterized by cerebral plaques composed of amyloid-β (Aβ) peptides, which are produced from intramembrane proteolysis of amyloid precursor protein by γ-secretase. Despite its paramount importance, the mechanism of Aβ peptide release from γ-secretase remains unknown. Here, we have shed light on this process through all-atom enhanced sampling simulations using a novel Ligand Gaussian-accelerated Molecular Dynamics method. Our simulations unprecedentedly captured dissociation of shorter Aβ40 and Aβ42 peptides from wildtype γ-secretase with their C-terminus initially positioned near the enzyme catalytic aspartates. In contrast, Aβ40 and Aβ42 remained bound to γ-secretase with E333A mutation in the extracellular domain of the nicastrin subunit. The simulations also uncovered critical roles of highly dynamic protein domains in Aβ release, including the hydrophilic loop 1 and TM6a helix in the presenilin catalytic subunit and the α5 helix in the nicastrin ectodomain, offering unique perspectives for interpretation of available experimental data. In summary, accelerated molecular simulations have revealed the dynamic mechanism of Aβ peptide release from γ-secretase, a key step in pathogenesis of AD.

**Significance:** Alzheimer’s disease is associated with accumulation of amyloid-β (Aβ) peptides in the brain, yet how these peptides are released from the enzyme that produces them, γ-secretase, remains unknown. Using enhanced-sampling molecular dynamics simulations, we reveal an atomistic mechanism of Aβ peptide release from γ-secretase and further identify coordinated movements of highly dynamic regions in the presenilin catalytic subunit and nicastrin ectodomain of γ-secretase that facilitate Aβ release. Moreover, mutation in nicastrin allosterically prevents Aβ dissociation, highlighting a previously unrecognized role of nicastrin. Our findings therefore establish Aβ product release as a regulated step in γ-secretase function and offer unique dynamic insights into this critical process in Alzheimer’s disease.

## Introduction

Alzheimer’s disease (AD) is a neurodegenerative disorder characterized by progressive cerebral atrophy and cognitive decline and accounts for more than 80% of dementia cases (1). A defining pathological feature of AD is the deposition of amyloid-β (Aβ) peptides, particularly the Aβ42 species, which forms cerebral plaques years before the onset of clinical symptoms (2, 3). Aβ is generated from amyloid precursor protein (APP) through sequential cleavage by β-secretase and γ-secretase. β-secretase cleavage of APP generates the membrane-bound C-terminal fragment C99, whereas α-secretase cleavage produces C83 fragment. Then C99 is processively proteolyzed by γ-secretase to generate Aβ peptides of different lengths (4), which is determined by the cleavage and the trimming activity of γ-secretase (5, 6).

γ-secretase is a membrane-embedded aspartyl protease complex composed of four subunits-Presenilin-1 (PS1), Nicastrin (NCT), APH1a and Pen-2 (**Fig. 1A**) (7). It is called “the proteasome of the membrane” that cleaves 140+ peptide substrates including APP and Notch (8, 9). PS1 contains the enzyme catalytic active site with two conserved aspartates D257 and D385 (10, 11). APP processing begins with epsilon (ε)-cleavage of C99 to generate Aβ48 or Aβ49, followed by sequential trimming of three to four residues through two major pathways (12): Aβ48→Aβ45→Aβ42→Aβ38 and Aβ49→Aβ46→Aβ43→Aβ40. Familial Alzheimer’s disease (13) (FAD)-associated mutations in the substrate or enzyme alter the ε-cleavage and/or tripeptide trimming, thereby shifting processing towards the longer and more aggregation-prone Aβ42 species (14–16).

**Figure 1:**
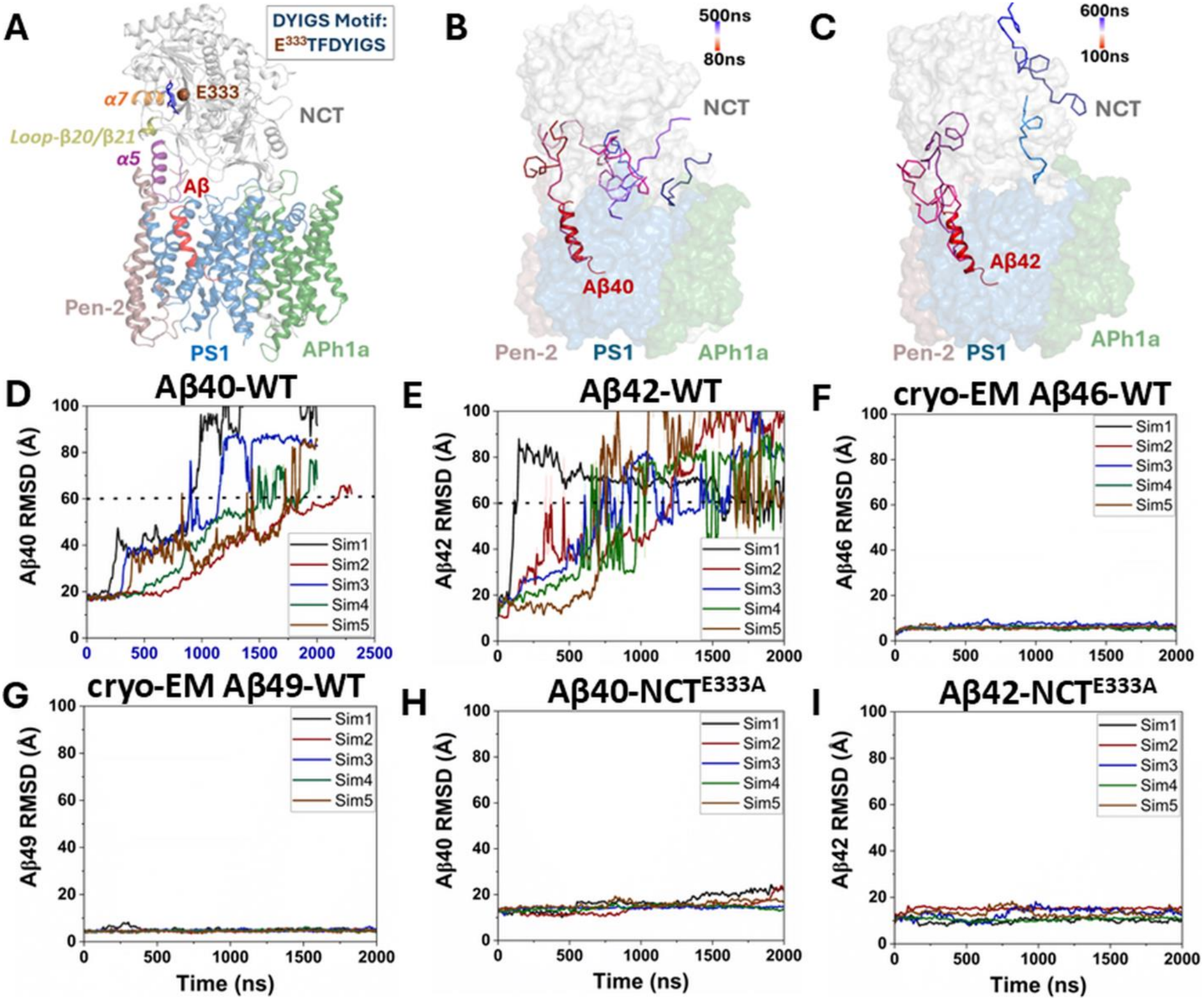
LiGaMD3 simulations captured dissociation of Aβ40 and Aβ42 peptides from WT γ-secretase. **(A)** Example simulation starting structure of Aβ peptide-bound WT γ-secretase complex, highlighting the alpha-5 (α5) helix, loop connecting β20/β21, alpha-7 (α7) helix and the DYIGS motif (blue sticks) in the Nicastrin (NCT) subunit. Representative dissociation pathways of the **(B)** Aβ40 peptide and **(C)** Aβ42 peptide from WT γ-secretase complex. RMSDs of the Aβ peptides relative to the initial bound conformations calculated from LiGaMD3 simulations of the **(D)** Aβ40-WT, **(E)** Aβ42-WT, **(F)** cryo-EM Aβ46-WT and **(G)** cryo-EM Aβ49-WT γ-secretase complex, and **(H)** Aβ40-E333A^NCT^ and **(I)** Aβ42-E333A^NCT^ mutant γ-secretase complex. Shorter Aβ peptides were set up with their C-terminus positioned near the PS1 catalytic aspartates as they would be generated through tripeptide trimming of Aβ43 and Aβ45, respectively. The longer Aβ peptides were positioned for tripeptide trimming as obtained in the cryo-EM structures (26).

So far, structural, biochemical, and computational studies have substantially advanced our understanding of γ-secretase activation, substrate recognition, and processive proteolysis (17–20). However, a critical step of AD pathogenesis remains unknown - how do the cleaved Aβ products dissociate from γ-secretase to form cerebral plaques? The pathways and mechanism of Aβ release from γ-secretase remain unresolved. It is also unclear how different Aβ species differ in their ability to dissociate from γ-secretase.

In this context, several studies (21–23) have investigated how substrates are initially recognized and recruited to the γ-secretase complex. The conserved NCT DAP domain, particularly E333 (**Fig. 1A**), has been reported to be essential for substrate recognition but not for PS1 catalytic activity, suggesting that NCT may be a receptor for substrate recruitment (21). Structural and sequence analysis identified E333 as a conserved glutamate positioned within a region analogous to the substrate-binding pocket of aminopeptidases, where the carboxylate side chain interacts with the free N-terminal α-amino group of a substrate (21). Mutation of E333 to alanine markedly impaired APP processing and γ-secretase activity, whereas the conservative E333D substitution retained the residual activity (21). Importantly, E333A did not substantially impair the ability of γ-secretase to cleave short fluorogenic peptide substrates but strongly inhibited intramembrane cleavage of longer APP- and Notch-derived substrates (21). These observations suggested that E333 is involved primarily in the substrate-recognition step preceding the catalytic processing step of the γ-secretase complex. The previous study further demonstrated that E333A affects NCT–substrate association and concluded that the DAP domain of NCT subunit, particularly E333 and its neighboring residues are crucial for substrate recognition and binding (21). However, a subsequent study suggested instead that the large NCT extracellular domain serves as a steric block to substrate entry, only allowing lateral entry of membrane-bound substrates with short extracellular regions (24). Thus, the role of E333 and the DAP domain of NCT in γ-secretase substrate binding remains unclear. Photoaffinity mapping (22) further characterized the substrate-binding interfaces within γ-secretase complex and showed that NCT and Pen-2 serve as exosites involved in substrate binding (22). Moreover, C99 was found to interact strongly with NCT through specific N-terminal residues (particularly E3, H6 and A30), whereas the shorter C83 substrate interacts more weakly with NCT through a different residue (F20), suggesting that substrate binding to NCT depends on conformational flexibility and substrate–exosite compatibility (23). Therefore, these studies (21–24) highlight an important role of nicastrin in substrate binding, although the mechanisms of NCT-substrate interactions in γ-secretase function remain unclear.

In the present study, we have employed all-atom enhanced sampling simulations with the Ligand Gaussian-accelerated Molecular Dynamics (LiGaMD3) method (25) to investigate molecular mechanisms of Aβ peptide release from γ-secretase. We simulated four substrate-bound γ-secretase complexes containing Aβ40 and Aβ42, along with Aβ40 and Aβ42 systems with E333A mutation in NCT. These four systems were set up with their substrate C-terminus positioned near the PS1 catalytic aspartates as they would be generated through tripeptide trimming of Aβ43 and Aβ45, respectively. The simulations captured complete release of Aβ40 and Aβ42 from WT γ-secretase and revealed coordinated rearrangements of highly dynamic regions in PS1 and NCT that facilitate Aβ peptide release. In contrast, the NCT E333A mutation altered the hydrogen-bonding network near the putative substrate-binding site in NCT and abolished the Aβ dissociation. LiGaMD3 simulations were also performed on cryo-EM structures of the Aβ46 and Aβ49-bound γ-secretase complexes (26), in which the substrate were positioned for subsequent tripeptide trimming with their C-terminal residues occupying the S1’, S2’, and S3’ pocket in PS1. These longer Aβ peptides (Aβ46/49) remained bound in WT γ-secretase during the LiGaMD3 simulations as in the cryo-EM conformations (26). Together, these findings provide an atomistic model of Aβ product release and identify key structural elements that regulate this previously unresolved step in pathogenesis of AD. These findings also extend the current mechanistic understanding of γ-secretase beyond substrate binding and proteolysis, and provide a framework for understanding how alterations in NCT-mediated substrate interactions may influence Aβ processing.

## Results

### LiGaMD3 simulations captured shorter Aβ peptide release from the wild-type γ-secretase complex

In this study, the cryo-EM structure of Aβ46 (26) was used as the starting template to generate computational models of the Aβ40 and Aβ42 substrates using a residue-replacement approach (27). The resulting starting structures positioned the C-terminus of Aβ40 and Aβ42 near the catalytic aspartate residues in PS1 as they would be generated through tripeptide trimming of Aβ43 and Aβ45, respectively. These structures were specifically prepared to represent a substrate conformation conducive to Aβ release **(*SI Appendix*, Materials and Methods)**.

In five independent 2000 ns LiGaMD3 production simulations, the Aβ40 peptide dissociated from the γ-secretase complex at ∼80-500 ns, for which RMSD of the peptide relative to the initial bound conformation increased to ≥ 60 Å (**Fig. 1B, 1D and *SI Appendix,* Movie S1)**. We calculated 2D free energy profile of the Root Mean Square Deviations (RMSDs) of NCT and Aβ40 relative to their starting conformations by combining all the LiGaMD3 production simulations through energetic reweighting (28). Three low-energy conformational states were identified from the resulting free energy profile (**Fig. 2A**), i.e., the “Partially Dissociated 1/Closed” (PD1/C), “Partially Dissociated 2/Open” (PD2/O), and “Dissociated/Open” (D/O). Aβ40 sampled two intermediate low-energy conformations (PD1 and PD2) before complete dissociation from γ-secretase (**Fig. 2A**), following a two stepwise process (**Fig. 1B**). Binding site on nicastrin is composed of the α5 helix, β20-β21 loop and α7 helix and is adjacent to the DAP domain corresponding to the DYIGS motif and peptidase homologous region (**Fig. 1A**).

**Figure 2:**
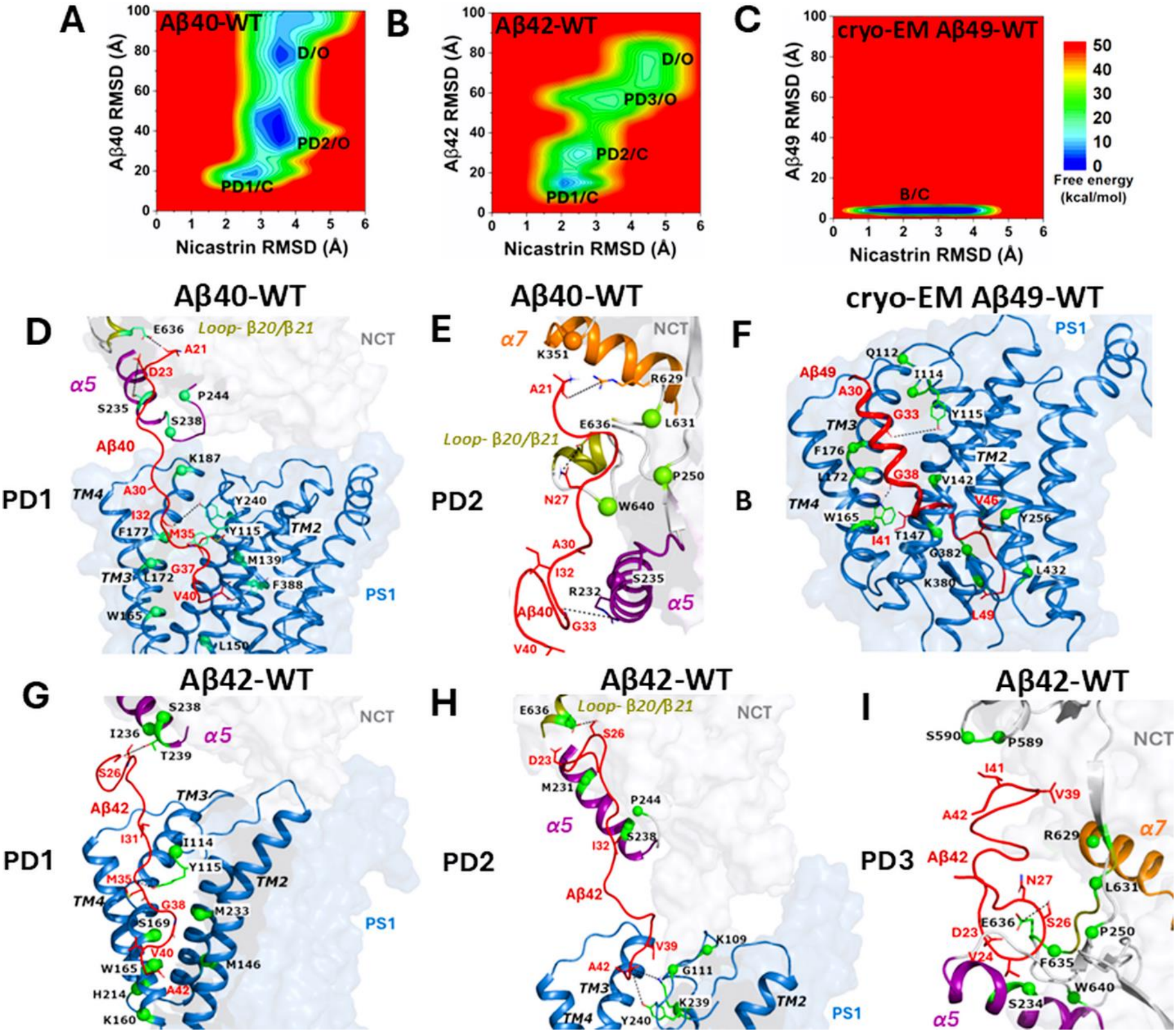
Free energy profiles characterizing the internal motion of Nicastrin (NCT) and Aβ peptide RMSD relative to the starting conformations calculated by combining the five LiGaMD3 simulations of the **(A)** Aβ40-WT, (B) Aβ42-WT and (C) cryo-EM Aβ49-WT γ-secretase complex. The low-energy states are labeled as “Bound/Closed” (B/C), “Partially Dissociated 1/Closed” (PD1/C), “Partially Dissociated 2/Closed” (PD2/C), “Partially Dissociated 2/Open” (PD2/O), “Partially Dissociated 3/Open” (PD3/O) and “Dissociated/Open” (D/O). (D) In the PD1 state, Aβ40 was stabilized by interactions with NCT and PS1. The N-terminal region of Aβ40 peptide was anchored to NCT while the C-terminal region remained bound to the active site in PS1. **(E)** In the PD2 state, Aβ40 dissociated from PS1 and interacted with NCT at a metastable binding site. **(F)** In the B/C state, Aβ49 remained stably bound to the active site in PS1. **(G)** In the PD1 state, Aβ42 was stabilized by interactions with NCT and PS1. The N-terminal region of Aβ42 peptide was anchored to NCT while the C-terminal region remained bound to the active site in PS1. **(H)** In the PD2 state, the N-terminal region of Aβ42 entered further into the NCT binding site peptide while the C-terminal region remained anchored to the extracellular loop HL1 connecting TM2 and TM3 transmembrane helices and **(I)** In the PD3 state, Aβ42 dissociated from PS1 and interacted with NCT at a metastable binding site. Shorter Aβ peptides were set up with their C-terminus positioned near the PS1 catalytic aspartates as they would be generated through tripeptide trimming of Aβ43 and Aβ45, respectively. The longer Aβ peptides were positioned for tripeptide trimming as obtained in the cryo-EM structures (26).

In the first step as Aβ40 sampled the PD1/C state, characterized by NCT RMSD around ∼2–3 Å (closed conformation) and Aβ40 RMSD of ∼15–18 Å relative to the initial bound conformation (**Fig. 2A**), the N-terminal region of the Aβ40 moved outside of PS1 and became anchored to the α5 helix in NCT, while the C-terminal region remained bound to the PS1 subunit (**Fig. 2D**). Residues A21 and D23 from the N-terminal region of the Aβ40 formed hydrogen bonds with residues E636 and S235 in NCT, whereas the C-terminal region of Aβ40 (A30, I32, M35, G37, and V40) was stabilized within PS1 by forming hydrophobic interactions with residues lining the TM2-TM3 substrate-binding tunnel, including Y115, M139, W165, L172, F177, Y240 and F388 (**Fig. 2D**). The PD1/C state thus represents the peptide disengagement from the catalytic pocket in PS1 but not yet being released from the enzyme complex.

In the second step as Aβ40 sampled the PD2/O state, NCT subunit adopted a more open conformation, resulting in an increase of RMSD to ∼3.5–4.5 Å, along with an increase of Aβ40 RMSD to ∼35–45 Å (**Fig. 2A**), indicating complete release of Aβ40 from PS1 and further binding to the NCT domain (**Fig. 2E**). Aβ40 bound to a metastable binding site on the NCT subunit surface that was formed by the α5 helix, β20/β21 loop, and α7 helix in NCT (**Fig. 2E**). Residues A21 and N27 in N-terminal region in Aβ40 formed hydrogen bonds with residues R629 and E636 in NCT, respectively, whereas C-terminal residues (A30, I32, G33, and V40) in Aβ40 formed hydrophobic contacts with residues in the α5 helix of NCT along with one hydrogen bond formed between G33 in Aβ40 and R232 in NCT (**Fig. 2E**). These structural rearrangements allowed Aβ40 to remain transiently bound to NCT while progressing toward complete dissociation into the extracellular solvent.

For the Aβ42-bound WT γ-secretase, Aβ42 dissociated from the enzyme complex at ∼100-600 ns in all the five 2000 ns LiGaMD3 simulations, for which RMSD of the peptide relative to the initial bound conformation increased to ≥ 60 Å (**Fig. 1C, 1E, and *SI Appendix,* Movie S2)**. In the 2D free energy profile of the RMSDs of NCT and Aβ42 relative to their starting conformations (**Fig. 2B**), four low-energy conformational states were identified, i.e., the “Partially Dissociated 1/Closed” (PD1/C), “Partially Dissociated 2/Closed” (PD2/C), “Partially Dissociated 3/Open” (PD3/O), and “Dissociated/Open” (D/O). Notably, the binding site for Aβ40 and Aβ42 on NCT was similarly located near the α5 helix, β20–β21 loop, and α7 helix (**Fig. 1A**). However, in contrast to Aβ40, Aβ42 dissociated completely into the solvent from γ-secretase following a three stepwise pathway (**Fig. 1C and 2G-I)**.

In the first step as Aβ42 sampled the PD1/C state, characterized by NCT RMSD around ∼2 Å (closed conformation) and Aβ42 RMSD of ∼10–15 Å relative to the initial bound conformation (**Fig. 2B**), the N-terminal region of the Aβ42 became anchored to the α5 helix in NCT, while the C-terminal region remained bound to the PS1 subunit (**Fig. 2G**). Residue S26 from the N-terminal region of the Aβ42 formed a hydrogen bond with residue T239 in NCT, whereas the C-terminal region of Aβ42 (I31, M35, G38, V40, and A42) was stabilized within PS1 by forming hydrophobic interactions with residues lining the TM2-TM3 substrate-binding tunnel, including I114, Y115, M146, W165 and M233 (**Fig. 2G**). These structural features suggest that Aβ42 remains transiently bound to both PS1 and NCT subunits in the PD1/C state.

In the second step as Aβ42 sampled the PD2/C state, NCT remained in a relatively closed conformation, maintaining an RMSD of ∼2.5–3.0 Å, while Aβ42 RMSD increased to ∼25–35 Å (**Fig. 2B**). The N-terminal region in Aβ42 moved further into the NCT binding site while the C-terminal region remained bound to PS1 via extracellular loop 1 (HL1) (**Fig. 2H**). The N-terminal region of Aβ42 (mainly D23, S26 and I32) was stabilized by the NCT binding site residues, including E636, M231, P244 and S238, while the C-terminal region formed interactions with HL1 loop with two hydrogen-bonded interactions between A42 and K239 and Y240 residue pairs (**Fig. 2H**). Compared with PD1/C state, Aβ42 established fewer contacts with PS1 while remaining primarily bound to the NCT binding site, indicating continued outward movement of the substrate from the enzyme complex.

In the third step preceding the complete release of Aβ42, the peptide sampled the PD3/O state. The NCT subunit adopted a more open conformation, resulting in an increase of RMSD to ∼3.5-4.5 Å, along with an increase of Aβ42 RMSD to ∼50–55 Å (**Fig. 2B**), indicating complete release of Aβ42 from PS1 (**Fig. 2I**). Aβ42 binding was primarily stabilized by hydrophobic interactions with NCT residues including S234, P250, P589, S590, R629, L631, F635, E636 and W640 (**Fig. 2I**). These coordinated structural rearrangements positioned the Aβ42 to remain transiently bound to NCT while progressing towards complete release.

### E333A mutation in Nicastrin disrupts Aβ peptide release by remodeling the substrate binding interface in mutant γ-secretase

A previous study (21) has suggested a critical role for residue E333 within the DAP domain (DYIGS and peptidase-homologous) in NCT for substrate recognition and binding in γ-secretase. Previous studies have also suggested important roles of nicastrin and its residue E333 in substrate binding and recognition (21–24). We therefore simulated two additional systems, Aβ40-E333A^NCT^ and Aβ42-E333A^NCT^, in which the E333 residue was replaced with alanine, to investigate the role of E333A mutation in Aβ peptide release. These two systems are also setup in a similar way as Aβ40/42-bound WT systems with their C-terminus of Aβ40 and Aβ42 positioned near the PS1 catalytic aspartates **(*SI Appendix*, Materials and Methods)**. In contrast, none of the five 2000ns LiGaMD3 simulations captured dissociation of Aβ40/42 peptides from the E333A^NCT^ mutant γ-secretase complex (**Fig. 1H, 1I and *SI Appendix*, Movie S3)**. 2D free-energy profiles of the RMSDs of NCT and Aβ40/42 relative to their starting conformations revealed only one low-energy state – the “Bound/Closed” (B/C) characterized by NCT RMSD of ∼2-3 Å (closed conformation) and Aβ RMSD of ∼8–12 Å **(*SI Appendix*, Fig. S1A and S1B)**.

Time-course plots revealed an important difference in Aβ peptide behavior between the WT and E333A^NCT^ systems. In contrast to Aβ40/42-WT, where the Aβ RMSD increased substantially during the simulations, reaching values ≥ 60 Å in multiple runs (**Fig. 1D and 1E**), the Aβ peptides in the Aβ40/42-E333A^NCT^ mutant simulations remained close to the initial bound state, with Aβ RMSD maintained below ∼15 Å (**Fig. 1H and 1I**). This difference was particularly notable because E333 was not located directly in the metastable binding site in NCT (**Fig. 1A**), suggesting that the effect of the mutation was unlikely to arise simply from removal of a direct E333–Aβ interaction. Instead, the association of Aβ40/42 with PS1 in the mutant systems suggested that E333 influences the peptide release indirectly by regulating the structural and dynamic properties of the surrounding metastable binding site in NCT. Thus, we hypothesized that E333 functions as an allosteric regulator in the NCT substrate-binding interface, in which the local structural changes caused by the removal of the E333 side chain propagate to neighboring residues and alter the substrate binding site required for Aβ peptide release.

To further understand the molecular basis of this hypothesis, we examined the interactions formed by E333 with its neighboring residues (D336, Y337, I338, S340 and S426) across the independent simulations **(*SI Appendix*, Figs. S2 and S3)**. In both Aβ40/42-bound WT, E333 formed stable interactions with its neighboring residues (importantly with S340 and S426) throughout the simulations **(*SI Appendix*, Figs. S2A-E and S3A-E)**. In contrast, replacing E333 with alanine abolished its interactions with S340 and S426 in the mutant **(*SI Appendix*, Figs. S2F-J and S3F-J)**. Structural comparison in ***SI Appendix,* Fig. S4** showed how this local interaction loss could influence Aβ release. In the Aβ40/42-bound WT systems, E333 was positioned between residues S340 and S426, maintaining the hydrogen-bonding network that stabilized the local architecture within the NCT binding site **(*SI Appendix*, Fig. S4A)**. Upon the mutation, the hydrogen-bond interactions were eliminated and S426 underwent a conformational rearrangement with its side chain moving away from its WT orientation **(*SI Appendix*, Fig. S4B)**. This resulting loss of interaction network changed geometry of the local NCT binding interface, underlying stabilized binding of the shorter Aβ peptides in the E333A^NCT^ mutant systems.

### Longer Aβ peptides remained stably bound in the active site of wildtype γ-secretase

In this study, we also performed LiGaMD3 simulations on γ-secretase bound by the longer Aβ46 and Aβ49 peptides using their cryo-EM structures (26) **(*SI Appendix*, Materials and Methods)**. Unlike the Aβ40/42-bound WT systems which were set up such that the substrate C-terminus was positioned near the catalytic aspartate residues, the longer Aβ peptides were positioned for tripeptide trimming as obtained in the cryo-EM structures (26). With this setup, Aβ46 and Aβ49 remained stably bound and tightly associated within the catalytic PS1 subunit throughout the LiGaMD3 simulations, with RMSD of the peptides relative to the cryo-EM bound conformations (26) maintained at ∼5-6 Å (**Fig. 1F, 1G and *SI Appendix,* Movie S4)**.

In the 2D free energy profiles of the RMSDs of NCT and Aβ46/49 relative to their cryo-EM bound conformations (**Fig. 2C and *SI Appendix*, Fig. S1C)**, only one “Bound/Closed” (B/C) low-energy state was identified. In the B/C state, the C-terminal region of Aβ49 formed stable interactions with the PS1 catalytic active site, while the N-terminal region of Aβ49 remained embedded within the transmembrane substrate-binding channel (**Fig. 2F**) and formed two hydrogen-bond interactions between the G33-Y115 and G38-W165 residue pairs (**Fig. 2F**).

### Role of Nicastrin in Aβ peptide release

To further investigate the role of NCT in Aβ peptide release, we examined the NCT motion relative to the PS1 catalytic subunit by calculating the RMSD of NCT after aligning PS1 in the enzyme complex **(*SI Appendix*, Fig. S5)**. In both Aβ40/42-bound WT, it was observed that NCT RMSD increased drastically to ∼60 Å relative to the starting conformation, reflecting a pronounced movement in NCT relative to the PS1 subunit **(*SI Appendix*, Fig. S5A-B)**. In contrast, for the mutant systems (Aβ40/42-bound E333A^NCT^), NCT RMSD remained centered around ∼10-15 Å throughout the LiGaMD3 simulations **(*SI Appendix*, Fig. S5E-F)**, indicating reduced NCT movement. We also calculated the center-of-mass (COM) distance between NCT and PS1 in these systems **(*SI Appendix*, Fig. S6)** and consistent with the previous observation, the COM distance increased substantially as the peptides underwent dissociation in the Aβ40/42-WT systems, reaching values above ∼80 Å **(*SI Appendix*, Fig. S6A-B)**. In contrast, the COM distance between NCT and PS1 remained centered around ∼55–60 Å in the simulations with NCT mutation (Aβ40/42-bound E333A^NCT^) **(*SI Appendix*, Fig. S6E-F)**. We further characterized the NCT conformational change by monitoring RMSD of the NCT lid region, which connects the small and large lobes of the NCT ectodomain **(*SI Appendix*, Fig. S7)**. In the Aβ40/42-WT systems, the lid RMSD exhibited a pronounced increase to ∼40–50 Å as the peptides transitioned towards the dissociated states **(*SI Appendix*, Fig. S7A-B)**, whereas the lid RMSD remained comparably small in the systems with NCT mutation **(*SI Appendix*, Fig. S7E-F)**. Therefore, Aβ peptide release from γ-secretase is accompanied by a separation of the NCT ectodomain from the PS1 catalytic subunit, as well as large internal conformational changes of the NCT. In case of longer Aβ peptides (Aβ46/49) which were positioned for subsequent tripeptide trimming using the cryo-EM structures (26), the NCT RMSD, the COM distance between NCT and PS1 and finally the lid RMSD all remained stable throughout the LiGaMD3 simulations **(*SI Appendix*, Fig. S5C-D) (*SI Appendix*, Fig. S6C-D) (*SI Appendix*, Fig. S7C-D)**.

We next examined dynamic residue correlations to determine whether the NCT conformational changes were directly coupled to Aβ peptide motions. The correlation matrices revealed stronger correlated motions between the Aβ40/42 peptides (residues 21 to 40 in Aβ40 and residues 20 to 42 in Aβ42) and the NCT domain (residues 34 to 700 in NCT) in the WT systems (**Fig. 3A,B Upper Panel, *SI Appendix*, Figs. S8A,B and S9A,B)**. These correlations suggested coordinated movements between the Aβ40/42 peptides and NCT during peptide dissociation. Mutant systems such as Aβ40/42-E333A^NCT^ (residues 21 to 40 in Aβ40 and residues 20 to 42 in Aβ42) showed markedly weaker or disrupted correlations with the NCT domain (residues 34 to 700 in NCT). These reduced correlations indicate that peptide motions were less coordinated with those of NCT in these two systems. However, increased residue correlations were maintained between the Aβ peptides and PS1 subunit (residues 77 to 467 in PS1) in these two mutant systems, indicating their stronger dynamic coupling to PS1 (**Fig. 3A,B Lower Panel, *SI Appendix,* Figs. S8E-F and S9D-E)**. These differences in correlated residue motions suggested that Aβ release in the shorter Aβ40/42-bound WT γ-secretase complexes was associated with a shift in dynamic coupling toward NCT, whereas the Aβ40/42 in the E333A^NCT^ mutant systems remained more strongly coupled to PS1. Longer Aβ46/49 peptides which were positioned for subsequent tripeptide trimming maintained the residue correlations between the Aβ peptides (residues 24 to 46 in Aβ46 and residues 28 to 49 in Aβ49) and PS1 subunit (residues 77 to 467 in PS1), indicating their stronger dynamic coupling to PS1 in the bound active state **(*SI Appendix,* Figs. S8C-D and S9C)**.

**Figure 3:**
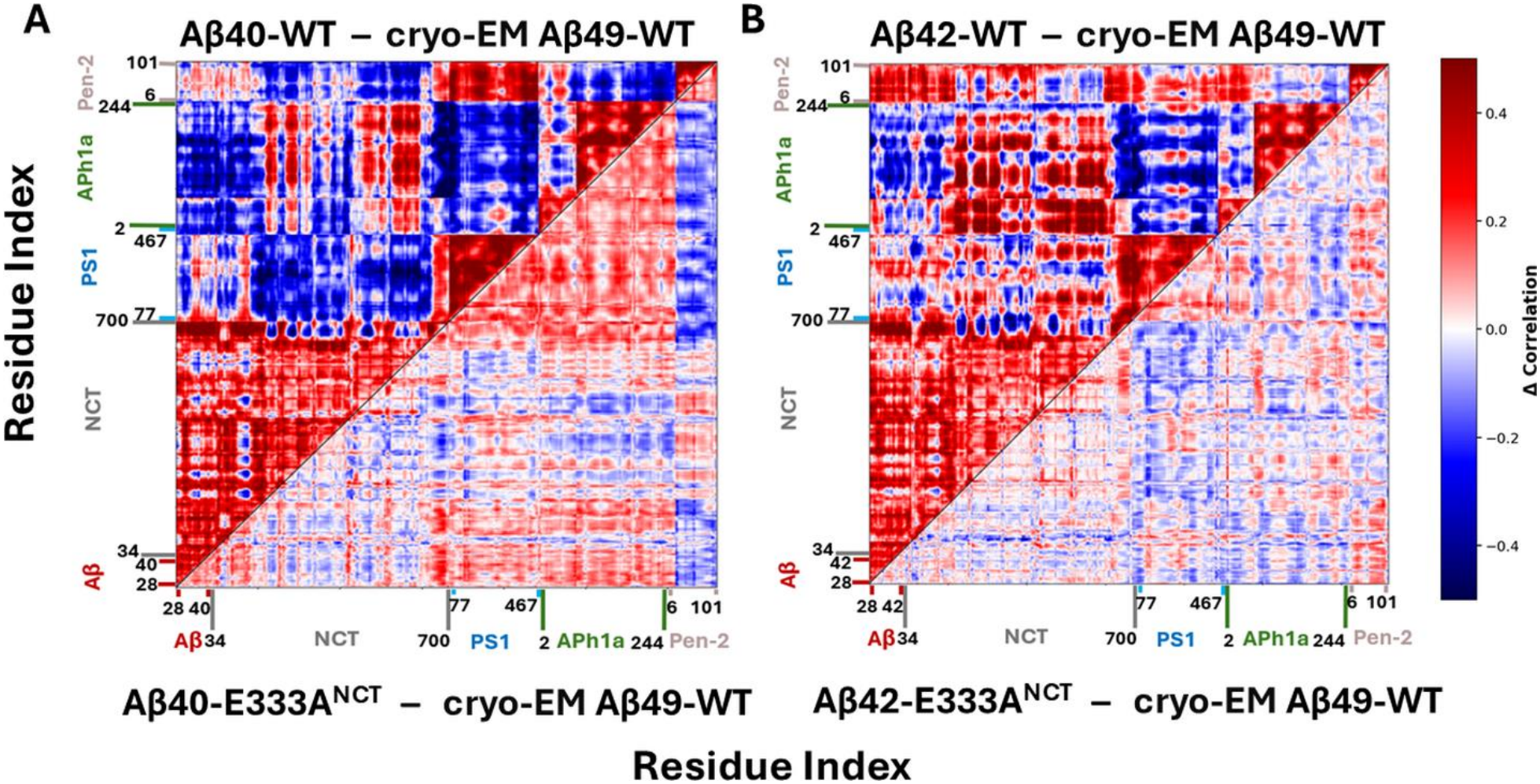
LiGaMD3 simulations of WT γ-secretase complex showed overall increased correlations between Aβ peptides and Nicastrin (NCT) with dissociation of Aβ40 and Aβ42. Correlation matrices were calculated for the γ-secretase complex by averaging the correlation values from individual MD simulations of each system. Changes in correlation values (ΔCorrelation) were calculated by subtracting the averaged correlation values of the cryo-EM Aβ49-WT γ-secretase complex from those of the (A) Aβ40-WT γ-secretase complex (Upper panel) v/s Aβ40-E333A^NCT^ mutant γ-secretase complex (Lower panel) and (B) Aβ42-WT γ-secretase complex (Upper panel) v/s Aβ42-E333A^NCT^ mutant γ-secretase complex (Lower panel). Shorter Aβ peptides were set up with their C-terminus positioned near the PS1 catalytic aspartates as they would be generated through tripeptide trimming of Aβ43 and Aβ45, respectively. The longer Aβ peptides were positioned for tripeptide trimming as obtained in the cryo-EM structures (26).

To further quantify the movement of NCT to facilitate Aβ peptide release, we calculated the change of Root Mean Square Fluctuations (ΔRMSF) in the protein residues. The RMSF value of each residue in the γ-secretase system of interest was subtracted from the corresponding RMSF value in the Aβ49-WT system. Resulting ΔRMSF values were mapped onto the γ-secretase structure (**Fig. 4**). The Aβ49-WT system had substrate stably bound throughout the simulations and was therefore used as a reference system to examine changes in the protein residue flexibility. Interestingly, increased fluctuations were observed in NCT and PS1 for the Aβ40/42-bound WT γ-secretase complexes (**Fig. 4A and B**), whereas the NCT and PS1 showed reduced fluctuations for both E333A mutant systems (Aβ40/42-bound E333A^NCT^) compared with the Aβ40/42-WT (**Fig. 4D and 4E**). Therefore, increased fluctuations in NCT and PS1, highly correlated motions between Aβ and NCT, and opening of the NCT subunit support a model in which NCT facilitates Aβ40/42 peptide release through coordinated conformational rearrangements. NCT and PS1 subunits remained stable throughout the LiGaMD3 simulations on the longer Aβ peptides (Aβ46/49) which were positioned for subsequent tripeptide trimming using the cryo-EM structures (26) (**Fig. 4C**).

**Figure 4:**
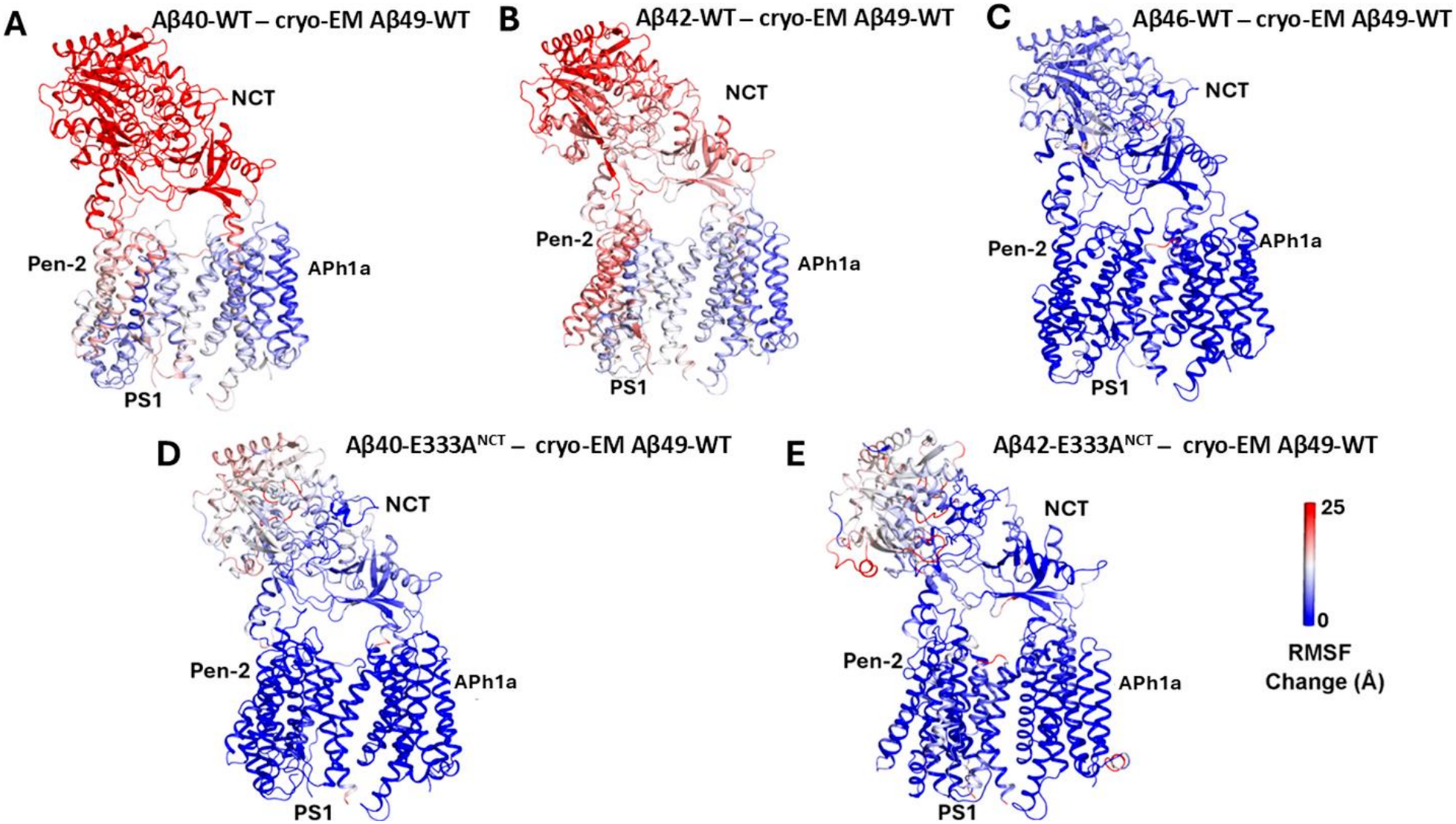
LiGaMD3 simulations of WT γ-secretase showed overall increased flexibility in Nicastrin (NCT) and Presenilin-1 (PS1) with dissociation of Aβ40 and Aβ42. Root-mean-square fluctuations (RMSFs) were calculated for the γ-secretase complex by averaging the RMSFs from individual MD simulations of each system. Changes in RMSFs (ΔRMSF) were calculated by subtracting the averaged RMSF values of the cryo-EM Aβ49-WT γ-secretase complex from those of the (A) Aβ40-WT, (B) Aβ42-WT and (C) cryo-EM Aβ46-WT γ-secretase, and (D) Aβ40-E333A^NCT^ and (E) Aβ42-E333A^NCT^ mutant γ-secretase, respectively. Shorter Aβ peptides were set up with their C-terminus positioned near the PS1 catalytic aspartates as they would be generated through tripeptide trimming of Aβ43 and Aβ45, respectively. The longer Aβ peptides were positioned for tripeptide trimming as obtained in the cryo-EM structures (26).

### Key structural domains identified in Presenilin-1 and Nicastrin for Aβ peptide release

Three key structural domains were found to be associated with Aβ peptide release (**Fig. 5J-L**): the TM6a helix and hydrophilic loop-1 (HL1) containing the Y115 residue in PS1, and the α5 helix in NCT. The analyses further revealed coordinated conformational changes in all three domains specifically in the Aβ40/42-bound WT, whereas these structural rearrangements were absent in the NCT mutant (Aβ40/42-bound E333A^NCT^) in which the Aβ peptides did not undergo dissociation.

**Figure 5:**
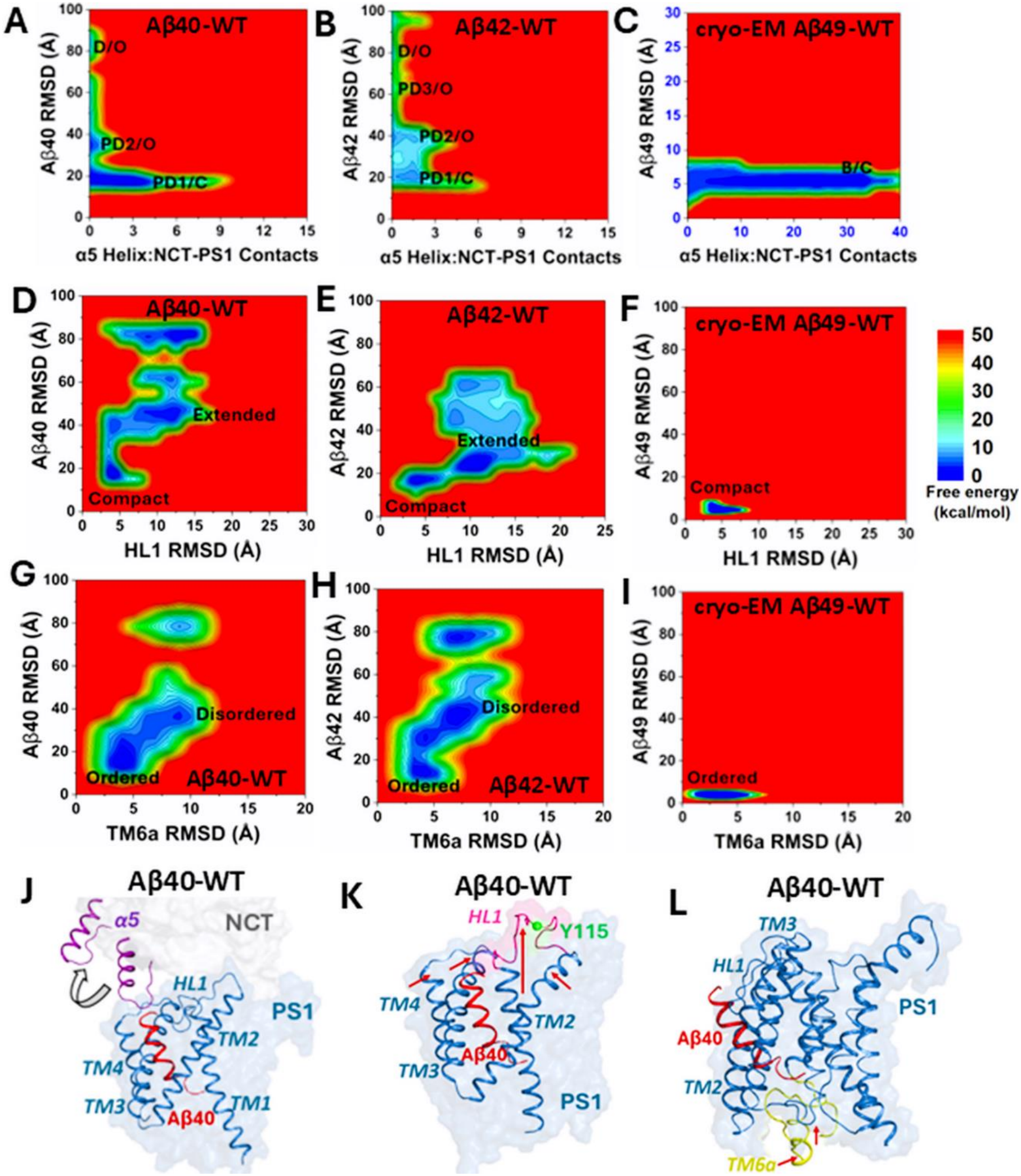
Free energy profiles characterizing the conformational rearrangements in Nicastrin (NCT) and Presenilin-1 (PS1) to facilitate Aβ peptide dissociation. **(A-C)** Free energy profiles regarding the number of contacts between the α5 helix in NCT and PS1 and Aβ peptide RMSD relative to the starting conformations calculated by combining the five LiGaMD3 simulations of the **(A)** Aβ40-WT, **(B)** Aβ42-WT and **(C)** cryo-EM Aβ49-WT γ-secretase complex. The low-energy states are labeled as “Bound/Closed” (B/C), “Partially Dissociated 1/Closed” (PD1/C), “Partially Dissociated 2/Open” (PD2/O), “Partially Dissociated 3/Open” (PD3/O) and “Dissociated/Open” (D/O). **(D-F)** Free energy profiles regarding HL1 RMSD and Aβ peptide RMSD relative to the starting conformations calculated by combining the five LiGaMD3 simulations of the **(D)** Aβ40-WT, **(E)** Aβ42-WT and **(F)** cryo-EM Aβ49-WT γ-secretase complex. Two low-energy states are identified as “Compact” and “Extended”. **(G-I)** Free energy profiles regarding TM6a RMSD and Aβ peptide RMSD relative to the starting conformations calculated by combining the five LiGaMD3 simulations of the **(G)** Aβ40-WT, **(H)** Aβ42-WT and **(I)** cryo-EM Aβ49-WT γ-secretase complex. Two low-energy states are identified as “Ordered” and “Disordered”. **(J)** Loss of contacts were observed between the α5 helix and PS1 as the α5 helix in NCT moved away from PS1 to facilitate Aβ40 release. **(K)** In PS1, outward movement of HL1 loop (Y115 residue) was observed (extended state) along with inward movements of TM2, TM3 and TM4 transmembrane helices and **(L)** Aβ40 dissociation from PS1 leads to the disordered state of antiparallel β-sheets and increased fluctuations in the TM6a helix. Shorter Aβ peptides were set up with their C-terminus positioned near the PS1 catalytic aspartates as they would be generated through tripeptide trimming of Aβ43 and Aβ45, respectively. The longer Aβ peptides were positioned for tripeptide trimming as obtained in the cryo-EM structures (26).

The TM6a helix, located within the PS1 active-site region, exhibited fluctuations during Aβ40/42 release. In the Aβ40/42-bound WT, the free-energy profiles of the RMSDs of TM6a and Aβ40/42 relative to their starting conformations revealed a shift from the ‘Ordered’ state towards a ‘Disordered’ state as the peptides underwent dissociation (**Fig. 5G,H**). For both Aβ40/42-WT, the ‘Ordered’ low-energy state was centered at ∼12-15 Å Aβ RMSD and ∼3–5 Å TM6a RMSD, whereas the ‘Disordered’ state was observed at a higher Aβ RMSD (∼35-40 Å) with increased TM6a RMSD (∼7–10 Å), corresponding to a disordered TM6a conformation (**Fig. 5G,H**). Structural analysis showed that this increased TM6a flexibility was also associated with the loss of its secondary structure, including disruption of the β-sheet formed between the N-terminus of PS1 TM7 and the C-terminal ends of PS1 TM6a and peptide substrate (**Fig. 5L**). In comparison, the free-energy profiles of the Aβ40/42-bound E333A^NCT^ mutant systems showed only one low-energy ‘Ordered’ state with the TM6a RMSD centered at ∼3–5 Å **(*SI Appendix*, Fig. S10A-B)**. Because the Aβ peptide in the mutant systems remained stably bound in PS1, the TM6a helix remained structurally ordered. Together, these results suggest that TM6a disordering is a structural feature associated with Aβ release.

The HL1 loop in PS1 was identified as the second important structural domain for Aβ peptide release. In the Aβ40/42-bound WT, the HL1 loop underwent a pronounced outward movement as the peptides dissociated from the γ-secretase complex (**Fig. 5K**). Free-energy profiles of the RMSDs of HL1 and Aβ40/42 relative to their starting conformations showed a transition from a ‘Compact’ state of HL1 with its RMSD centered around ∼3-5 Å to an ‘Extended’ state with the HL1 RMSD increased to ∼12-15 Å as Aβ40/42 progressed towards complete dissociation (**Fig. 5D,E**). This conformational transition corresponded to opening of the HL1 loop with outward movement of the Y115 sidechain to facilitate Aβ peptide release (**Fig. 5K**). In comparison, the free-energy profiles for mutant systems (Aβ40/42-bound E333A^NCT^) showed only the ‘Compact’ state with ∼3-5 Å RMSD for the HL1 **(*SI Appendix*, Fig. S11A-B)**. Therefore, the transition of HL1 from a compact to an extended conformation facilitated Aβ release. It has also been observed that in the cryo-EM structure of human γ-secretase in the substrate-free (apo) form (29) (PDB: 5A63), the atomic coordinates of TM6a and HL1 were missing, indicating their disordered nature in the absence of bound substrate.

Finally, we identified the third key structural domain – the α5 helix from the substrate-binding region in NCT. In the initial Aβ-bound γ-secretase structures, the α5 helix is “locked” on the extracellular surface of PS1, effectively maintaining NCT in a closed or constrained conformation (**Fig. 5J**). In Aβ40/42-bound WT, Aβ release was accompanied by outward movement of the α5 helix away from the PS1 subunit (**Fig. 5J**). Free-energy profiles of the Aβ40/42 RMSD and the number of contacts formed between the α5 helix in NCT and PS1 revealed a substantial reduction of the NCT α5 helix–PS1 contacts in the peptide dissociated state (**Fig. 5A,B**). In case of mutant systems (Aβ40/42-bound E333A^NCT^), the α5-helix maintained contacts with the PS1 subunit **(*SI Appendix*, Fig. S12A-B)**. Therefore, disengagement of the α5 helix from PS1 was closely associated with the opening motion in NCT to facilitate Aβ40/42 release.

In simulations on the longer Aβ46/49 peptides which were positioned for subsequent tripeptide trimming using the cryo-EM structures (26), the free-energy profiles of the Aβ46/49-bound WT systems showed only the ‘Ordered’ low-energy state for the TM6a RMSD (**Fig. 5I and *SI Appendix*, Fig. S10C)** and only the ‘Compact’ low-energy state for the HL1 RMSD (**Fig. 5F and *SI Appendix*, Fig. S11C)**. In these systems, HL1 remained intact and buried deeply in the central cavity of PS1 (**Fig. 2F**). In Aβ49-bound WT, Y115 also formed a hydrogen bond with G33 from the substrate (**Fig. 2F**). The α5-helix also maintained consistent contacts with the PS1 subunit throughout the simulations (**Fig. 5C and *SI Appendix*, Fig. S12C).**

### Aβ peptide release alters the enzyme active site

In a previous study (30), three independent 2 μs GaMD simulations (31) captured the spontaneous activation of APP-bound γ-secretase from its inactive cryo-EM structure. During this process, the two catalytic aspartates (D257 and D385) moved into close proximity, forming a hydrogen bond between protonated Asp257 and the carbonyl oxygen of Leu49 in the scissile amide bond, reducing the Cγ–Cγ distance between the two catalytic aspartates to ∼7 Å. A water molecule entered the active site and formed hydrogen bonds with both catalytic aspartates, becoming activated for nucleophilic attack on the carbonyl carbon of the substrate’s scissile bond. In the active state, the distance between the oxygen atom in the water molecule and the carbonyl carbon of Leu49 reached ∼3.8 Å, positioning the site for ε-cleavage at the Leu49–Val50 intersection (30).

In LiGaMD3 simulations on Aβ40/42-bound WT systems, Aβ release was accompanied by a progressive disruption of the catalytic geometry in PS1. For Aβ40-bound WT, the 2D free-energy profile calculated using the D257–D385 and G37–D385 distances revealed several distinct conformational states along the peptide dissociation pathway - “Partially Dissociated 1/Intermediate 1” (PD1/I1), “Partially Dissociated 2/Intermediate 1” (PD2/I1), “Partially Dissociated 2/Inhibited” (PD2/IN), “Dissociated/Intermediate 1” (D/I1) and “Dissociated/Inhibited” (D/IN) (**Fig. 6C**). The PD1/I1 state was characterized by a D257–D385 distance of ∼6-7 Å and a G37–D385 distance of ∼15-20 Å (**Fig. 6C and 6F**). As Aβ40 dissociated from PS1, the system transitioned into the PD2/IN state, where the G37–D385 distance increased to ∼35-40 Å while the D257–D385 distance decreased to ∼3-4 Å (**Fig. 6C and 6G**). The substantial reduction in the distance between the two catalytic aspartates suggests a rearrangement away from the catalytically active geometry in PS1. The free-energy profile further showed progression towards D/I1 and D/IN states, characterized by increasingly large G37–D385 distances (∼55 and ∼90 Å, respectively), reflecting progressive release of the Aβ40 away from the catalytic site in PS1 and ultimately to the dissociated state (**Fig. 6C**).

**Figure 6:**
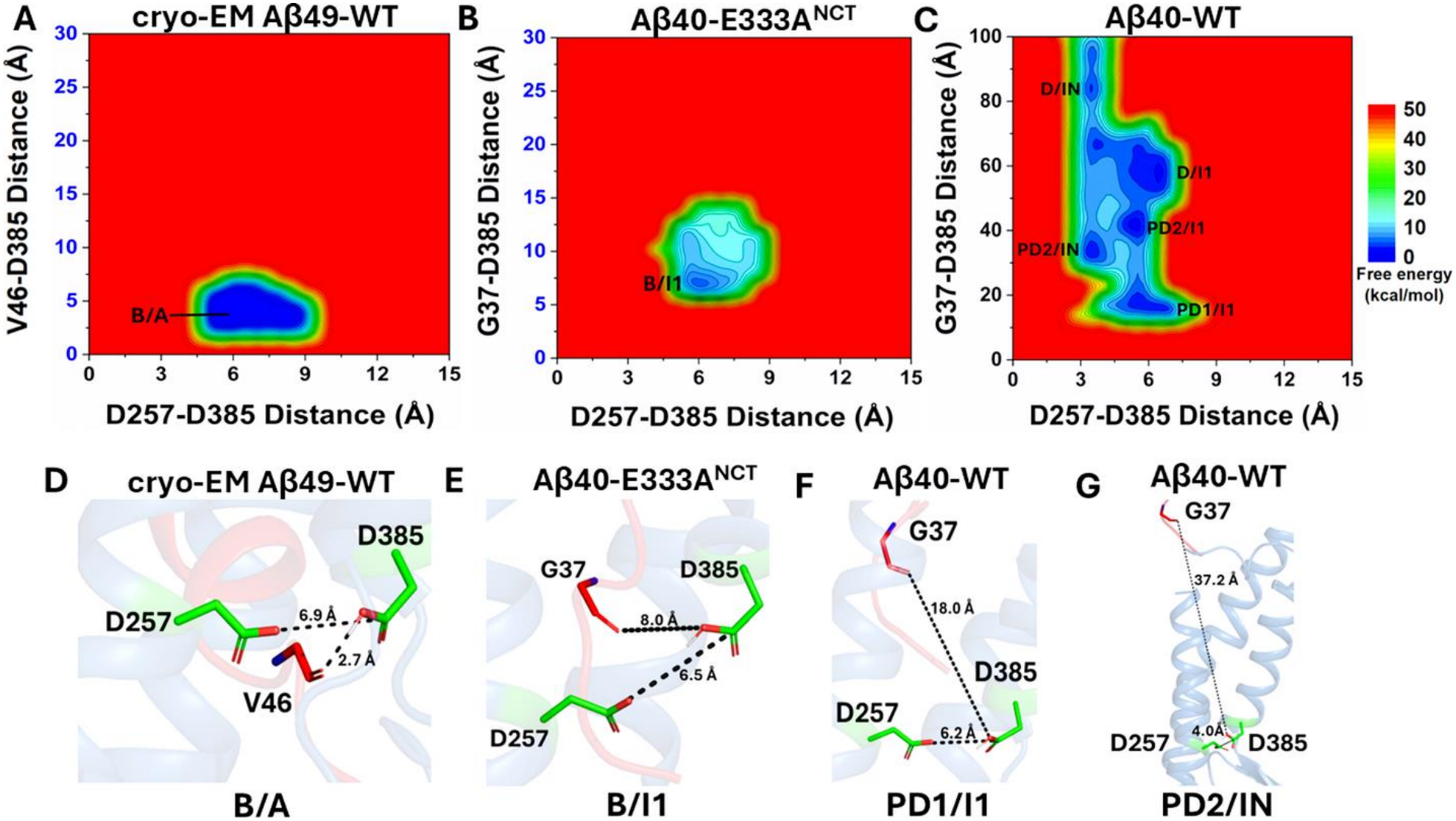
Free energy profiles of the distance between Presenilin-1 (PS1) residues D257 (atom Cγ) and D385 (atom Cγ) and distance between PS1 residue D385 (protonated oxygen) and Aβ peptide residue of the **(A)** V46 (carbonyl oxygen) in the cryo-EM Aβ49-WT γ-secretase complex, (B) G37 (carbonyl oxygen) in the Aβ40-E333A^NCT^ mutant γ-secretase complex and (C) G37 (carbonyl oxygen) in the Aβ40-WT γ-secretase complex. The low-energy conformational states are labeled “Bound/Active” (B/A), “Bound/Intermediate 1” (B/I1), “Partially Dissociated 1/Intermediate 1” (PD1/I1), “Partially Dissociated 2/Intermediate 1” (PD2/I1), “Partially Dissociated 2/Inhibited” (PD2/IN), “Dissociated/Intermediate 1” (D/I1) and “Dissociated/Inhibited” (D/IN). (D) The B/A state, for which the distance between PS1 residues D257 and D385 is ∼6.9 Å, and the distance between PS1 residue D385 and Aβ49 residue V46 is ∼2.7 Å. **(E)** The B/I1 state, for which the distance between PS1 residues D257 and D385 is ∼6.5 Å, and the distance between PS1 residue D385 and Aβ40 residue G37 is ∼8.0 Å. **(F)** The PD1/I1 state, for which the distance between PS1 residues D257 and D385 is ∼6.2 Å, and the distance between PS1 residue D385 and Aβ40 residue G37 is ∼18.0 Å and **(G)** The PD2/IN state, for which the distance between PS1 residues D257 and D385 is ∼4.0 Å, and the distance between PS1 residue D385 and Aβ40 residue G37 is ∼37.2 Å. Shorter Aβ peptides were set up with their C-terminus positioned near the PS1 catalytic aspartates as they would be generated through tripeptide trimming of Aβ43 and Aβ45, respectively. The longer Aβ peptides were positioned for tripeptide trimming as obtained in the cryo-EM structures (26).

Similar states were observed in the 2D free energy profile of Aβ42-bound WT calculated using the D257–D385 and G38–D385 distances – the “Partially Dissociated 1/Intermediate 1” (PD1/I1), “Partially Dissociated 2/Intermediate 2” (PD2/I2), “Partially Dissociated 3/Inhibited” (PD3/IN) and “Dissociated/Intermediate 1” (D/I1) **(*SI Appendix*, Fig. S13C)**. In the PD1/I1 state, the D257–D385 distance remained centered around ∼6-7 Å with the G38–D385 distance at ∼18-20 Å **(*SI Appendix*, Figs. S13C and S13F)**, whereas progression to the PD2/I2 state was accompanied by substantial peptide movement with the G38-D385 distance at ∼30-35 Å and the D257-D385 distance at ∼7-8 Å **(*SI Appendix*, Figs. S13C and S13G)**. In the subsequent PD3/IN state, the D257–D385 distance decreased to ∼3-4 Å, while the G38–D385 distance increased to ∼45-50 Å **(*SI Appendix*, Figs. S13C and S13H)**. The final D/I1 state corresponded to the dissociated peptide conformation (∼60-80 Å) with D257-D385 distance at ∼6 Å. Therefore, with peptide release of Aβ40 and Aβ42, PS1 became dynamic with fluctuating distance between the catalytic aspartates, even sampling the inhibited state (**Fig. 6C and *SI Appendix*, Fig. S13C)**.

In comparison to the Aβ40/42-bound WT, 2D free-energy profiles of the E333A^NCT^ mutant systems showed only one low-energy state – the “Bound/Intermediate I1” (B/I1) (**Fig. 6B and *SI Appendix*, Fig. S13B)**. In Aβ40-bound E333A^NCT^ γ-secretase complex, the D257–D385 distance centered around ∼6-7 Å, while the G37–D385 distance was ∼8-9 Å (**Fig. 6B**), similarly for the Aβ42-bound E333A^NCT^ system **(*SI Appendix*, Fig. S13B)**. In this state, the Aβ40/42 peptide residues (G37 and G38) were relatively distant from the protonated aspartate D385 in PS1 (**Fig. 6E and *SI Appendix*, Fig. S13E)**. Therefore, the Aβ40/Aβ42-E333A^NCT^ mutant systems remained bound but became trapped in an intermediate state.

In LiGaMD3 simulations on the longer Aβ peptides (Aβ49/46) which were positioned for subsequent tripeptide trimming, the Aβ49/46 peptides remained intact and stabilized within the active site in PS1 throughout the simulations as in the cryo-EM conformations (26). 2D free energy profiles identified only one low-energy state “Bound/Active” (B/A) (**Fig. 6A and *SI Appendix*, Fig. S13A)**. For Aβ49-bound WT, the B/A state was characterized by the distance between the two catalytic aspartates (D257–D385) in PS1 centered around ∼6–7 Å while the distance between V46 in Aβ49 and D385 in PS1 centered around ∼2-3 Å (**Fig. 6A and 6D**). A similar catalytic arrangement was also observed for Aβ46-bound WT, in which the B/A state was characterized by the D257–D385 distance around ∼6–7 Å and the T43–D385 distance around ∼3-4 Å **(*SI Appendix*, Fig. S13A and S13D)**. Therefore, both Aβ49/46 peptides maintained a catalytically active configuration with V46/T43 positioned near the protonated D385, being ready for the subsequent Aβ49 → Aβ46 and Aβ46 → Aβ43 trimming.

## Discussion

The PS1-containing γ-secretase complex is an intramembrane-cleaving protease which carries out proteolysis of substrates, including APP and Notch (8, 9). Current treatments for AD ease symptoms, but none has been clearly demonstrated to slow or prevent disease progression. The hallmark pathological criteria for AD diagnosis is the deposition of Aβ plaques in the brain (32). Aβ peptides are released products of processive proteolysis by γ-secretase. Dominant missense mutations in the APP substrate and the PS1 component of γ-secretase cause early-onset FAD (33) and these mutations result in deficient carboxypeptidase trimming of initially formed long Aβ peptides to shorter secreted forms (17, 18). High-resolution cryo-EM structures, biochemical experiments and molecular dynamics simulations have provided important insights into γ-secretase activation, APP recognition and substrate processing (17–20, 26, 34). However, a fundamental question in AD pathogenesis remains unresolved: how are the proteolytically generated Aβ peptides released from γ-secretase to ultimately contribute to plaque formation? The molecular mechanisms governing Aβ dissociation are poorly understood, and whether distinct Aβ species exhibit different propensities for release from γ-secretase is unknown.

Previous studies (21–24) have established NCT as an important substrate-recognition component of γ-secretase. In particular, the conserved DAP domain has been implicated in substrate binding (21), while photoaffinity-mapping studies have identified NCT as an exosite (22, 23) involved in the initial recruitment of substrates. Notably, mutation of E333 to alanine markedly impaired APP processing and γ-secretase activity; however, the E333A mutation did not impair the ability of γ-secretase to cleave short fluorogenic peptide substrates (21). These observations suggested a key role of E333 in the substrate recognition preceding catalytic processing by the γ-secretase complex (21). Here, our simulations further extend the important role of NCT from substrate recruitment to product release of Aβ peptides. We found that shorter Aβ40/42 peptides progressively disengaged from PS1 while transitioning to a metastable NCT binding site that was formed by the α5 and α7 helices and β20/β21 loop in NCT (**Figs. 1A, 2E and 2I)**. This binding to NCT was accompanied by increased Aβ–NCT correlated motions, increased fluctuations within NCT, and separation of NCT relative to PS1. These observations further suggest that NCT is not only a substrate receptor that recruits substrates to γ-secretase but also actively participates in product release by providing a transient metastable binding site and undergoing coordinated conformational rearrangements for Aβ dissociation.

The first high-resolution crystal structure of NCT was reported for its extracellular domain in *Dictyostelium purpureum* in 2014 (35). The NCT extracellular domain is organized into two large and small protein lobes. One of the most important structural observations was an extended loop from the small lobe that forms a lid over the large lobe. The conserved W145 in *D. purpureum* (corresponding to W164 in human NCT) helped stabilize the lid–large lobe interaction. This study further suggested a pocket in the large lobe to potentially function as a substrate-recruitment site. The pocket contains E289 and Y293 in *D. purpureum* NCT, corresponding to E333 and Y337 of human NCT, respectively (35). In this context, our LiGaMD3 simulations have also highlighted the high flexibility of the NCT lid that exhibited a pronounced increase in its RMSD to ∼40–50 Å as the Aβ peptides transitioned towards the dissociated states. In comparison, our simulations have identified a distinct metastable binding site for Aβ release on the NCT surface, which is formed by the NCT α5 and α7 helices and β20/β21 loop (**Fig. 1A**).

Furthermore, our simulations showed that E333A mutation in NCT abolished Aβ peptide release. Although E333 was not directly positioned within the metastable Aβ binding site in NCT, its mutation to alanine stabilized both Aβ40 and Aβ42 peptides within the enzyme complex and prevented the NCT opening. In Aβ40/42 bound to WT enzyme, E333 formed a hydrogen-bonding network with neighboring residues, particularly S340 and S426, whereas the E333A substitution disrupted these interactions. This local remodeling was further accompanied by the loss of α5 helix movement required for peptide release, despite initial anchoring of the N-terminus of Aβ peptides to α5 helix. These observations suggested a critical role of E333 as an allosteric regulator (rather than being located directly in the peptide-binding site) that maintained the structural conformation of the NCT binding interface required for peptide release, providing unique insights into the function of NCT for Aβ peptide release.

In addition, this study identified structural domains critical for Aβ peptide release – the TM6a and HL1 loop in PS1 and α5 helix in NCT (**Fig. 5**). In Aβ40/42-bound WT enzyme, the N-terminal region of the peptide first became anchored to the α5 helix, while its C-terminal region remained associated with PS1. Subsequent outward movement of the α5 away from PS1 coincided with further peptide movement out of the catalytic core in PS1 and ultimately towards complete release. This movement was accompanied by opening of the HL1 loop (including Y115) and increased flexibility of TM6a, suggesting that these multiple key structural elements worked together for Aβ peptide release. The absence of these coordinated rearrangements in the Aβ40/42-bound E333A^NCT^ mutant systems further suggests that these motions are associated specifically with the transition towards product release.

However, this study has several limitations. First, the starting simulation models do not include the complete N-terminus of the Aβ peptides as we used the cryo-EM templates (26). Consequently, the potential interactions between the missing N-terminal residues and NCT could not be fully assessed in our simulations. Nevertheless, we did not observe any direct contacts between E333 of NCT and the modeled Aβ peptides during the simulations. Furthermore, E333 is located relatively deep inside NCT, suggesting that direct interactions between this residue and the substrate N-terminal region could be limited, although such possibility could not be fully excluded yet. Second, we used the cryo-EM structures (26) to directly set up the simulations of Aβ46 and Aβ49 bound to γ-secretase, in which the peptides were positioned for tripeptide trimming (26). This setup of Aβ46/49 was different from that of Aβ40/42 whose C-terminus was positioned near the enzyme catalytic aspartates as they would be generated through tripeptide trimming of Aβ43 and Aβ45, respectively. Investigating the behavior of Aβ46 and Aβ49 with their C-termini positioned near the catalytic aspartates in a similar setup as Aβ40/42 will be subjected to future study.

The identification of a novel Aβ peptide binding site in NCT of γ-secretase further provides a potential new target for structure-based drug design. This site is formed by the α5 helix, β20-β21 loop and α7 helix and is adjacent to the DAP domain corresponding to the DYIGS motif and peptidase homologous region (**Fig. 1A**). Targeting this site could offer an alternative strategy to modulate γ-secretase function by altering conformational dynamics of the complex and ultimately the release of Aβ peptides. Our findings suggest that residue interactions in NCT allosterically influenced the Aβ peptide release. The new site will thus serve as a promising starting point for designing compounds that modulate Aβ processing. Further investigation of this binding site could therefore support the development of therapeutic strategies for AD while potentially avoiding known limitations associated with direct inhibition of the catalytic active site.

Collectively, our findings extend the current structural model of γ-secretase function by incorporating Aβ product release as a regulated conformational step following intramembrane proteolysis. The simulations suggest a sequential mechanism in which shorter Aβ40/42 peptides undergo complete dissociation from γ-secretase. Importantly, peptide release was accompanied by disruption of the catalytic geometry within PS1 subunit. The ability of the E333A mutation to prevent Aβ40/42 peptide release in E333A^NCT^ mutant systems further highlights the role of NCT in Aβ product release rather than solely serving as a substrate-recognition component. These results therefore provide an atomistic framework for deeply understanding how conformational dynamics within γ-secretase complex coordinate substrate processing and product release.

## Materials and Methods

LiGaMD3 simulations (25) were performed on four substrate-bound γ-secretase complexes containing Aβ40 and Aβ42 **(*SI Appendix*, Figs. S14A,B and S15A)**, along with Aβ40 and Aβ42 systems with E333A mutation in NCT **(*SI Appendix*, Figs. S14E,F and S15B)**. These four systems were set up with their C-terminus positioned near the PS1 catalytic aspartates as they would be generated through tripeptide trimming of Aβ43 and Aβ45, respectively. LiGaMD3 simulations were also performed on cryo-EM structures of the Aβ46 and Aβ49-bound γ-secretase complexes (26), in which the substrates were positioned for subsequent tripeptide trimming with their C-terminal residues occupying the S1’, S2’, and S3’ pocket in PS1 **(*SI Appendix*, Fig. S14C,D)**. The CHARMM36m force field parameters (36) were used for the protein, peptides, and lipids. CHARMM-GUI output files and scripts were used with default parameters to prepare the systems for simulations. All-atom LiGaMD3 simulations (25) were performed with a short cMD for 24 ns, LiGaMD3 equilibration for 48 ns and five independent LiGaMD3 production runs for 2000 ns on each system with randomized initial atomic velocities, except for Aβ40-bound WT, Sim2 was extended up to 2300ns to capture the complete Aβ release. Details about LiGaMD3 method, energetic reweighting, system setup, simulation protocol and simulation analysis are described in ***SI Appendix***.

## Supporting information

Supporting Information includes details about LiGaMD3 method, Supporting Table, Supporting Figures and Supporting Movies.

## Data Availability

Simulation files are available on Figshare through the following links:

Aβ40-bound WT γ-secretase system-https://doi.org/10.6084/m9.figshare.33995178

Aβ42-bound WT γ-secretase system-https://doi.org/10.6084/m9.figshare.33995478

Aβ46-bound WT γ-secretase system-https://doi.org/10.6084/m9.figshare.33996072

Aβ49-bound WT γ-secretase system-https://doi.org/10.6084/m9.figshare.33996195

Aβ40-bound E333A^NCT^ γ-secretase system-https://doi.org/10.6084/m9.figshare.33997458

Aβ42-bound E333A^NCT^ γ-secretase system-https://doi.org/10.6084/m9.figshare.33997533

## Supporting Information

The manuscript contains Supporting Information including details about LiGaMD3 method and energetic reweighting, simulation parameters required for LiGaMD3 simulations using AMBER, system setup, simulation protocol, simulation analysis, Supporting Table S1, Supporting Figures S1 to S15 and Supporting Movies S1 to S4.

## Acknowledgments

This work was supported by the NIH grant AG66986 (to M.S.W. and Y.M.) and the startup project 27110 at University of North Carolina - Chapel Hill (to Y.M.). This work used supercomputing resources with allocation award TG-MCB180049 through the Advanced Cyberinfrastructure Coordination Ecosystem: Services & Support (ACCESS) program, which is supported by National Science Foundation grants #2138259, #2138286, #2138307, #2137603, and #2138296, and project M2874 through the National Energy Research Scientific Computing Center (NERSC), which is a U.S. Department of Energy Office of Science User Facility operated under Contract No. DE-AC02-05CH11231 and the Research Computing Cluster at the University of North Carolina at Chapel Hill (UNC-CH).

## Author contributions

Y.M. designed research; K.J. performed research; K.J., Y.M. and M.S.W analyzed data; and K.J., Y.M. and M.S.W wrote the paper.

