## Supporting Information includes details about LiGaMD3 method, Supporting Table, Supporting Figures and Supporting Movies. for "Mechanism of amyloid-β peptide release from γ-secretase"

E-mail: Yinglong_Miao@med.unc.edu or mswolfe@ku.edu

### Materials and Methods

#### Ligand Gaussian-accelerated Molecular Dynamics 3 (LiGaMD3)

Based on GaMD (1, 2), Ligand GaMD 3 (LiGaMD3) (3) has been developed to efficiently explore the ligand binding and unbinding in proteins. Consider a system of small molecule $L$ binding to a protein $P$ in a biological environment $E$. The system comprises of $N$ atoms with their coordinates $r \equiv \{\vec{r}_1, \cdots, \vec{r}_N\}$ and momenta $p \equiv \{\vec{p}_1, \cdots, \vec{p}_N\}$ . The system Hamiltonian can be expressed as:

$$H(r,p) = K(p) + V(r) \tag{1}$$

where $K(p)$ and $V(r)$ are the system kinetic and total potential energies, respectively. Next, we decompose the potential energy into the following terms:

$$\begin{aligned} V(r) = {} & V_{P,b}(r_P) + V_{L,b}(r_L) + V_{E,b}(r_E) \\ & + V_{PP,nb}(r_P) + V_{PL,nb}(r_{PL}) + V_{PE,nb}(r_{PE}) \\ & + V_{LL,nb}(r_L) + V_{LE,nb}(r_{LE}) + V_{EE,nb}(r_E) \end{aligned} \tag{2}$$

where $V_{P,b}$, $V_{L,b}$ and $V_{E,b}$ are the bonded potential energies in protein $P$, small molecule $L$ and environment $E$, respectively. $V_{PP,nb}$, $V_{LL,nb}$ and $V_{EE,nb}$ are the self non-bonded potential energies in protein $P$, small molecule $L$ and environment $E$, respectively. $V_{PL,nb}$, $V_{PE,nb}$ and $V_{LE,nb}$ are the non-bonded interaction energies between *P-L*, *P-E* and *L-E*, respectively. According to classical molecular mechanics force fields (4, 5), the non-bonded potential energies are usually calculated as:

$$V_{nb} = V_{elec} + V_{vdW}, \tag{3}$$

where $V_{elec}$ and $V_{vdW}$ are the system electrostatic and van der Waals potential energies. The bonded potential energies are calculated as:

$$V_b = V_{bond} + V_{angle} + V_{dihedral}, \tag{4}$$

where $V_{bond}$, $V_{angle}$ and $V_{dihedral}$ correspond to the system bond, angle, and dihedral potential energies, respectively. Therefore, in LiGaMD3 (3), the essential nonbonded interaction potential energy of the ligand is calculated as:

$$V_L(r) = V_{LL,nb}(r_L) + V_{PL,nb}(r_{PL}) \tag{5}$$

In selective LiGaMD3 (3), we add a boost potential selectively to the $V_L(r)$ as follows:

$$\Delta V_L(r) = \begin{cases} \frac{1}{2} k_L \left( E_L - V_L(r) \right)^2, & V_L(r) < E_L \\ 0, & V_L(r) \geq E_L \end{cases} \tag{6}$$

where $E_L$ is the threshold energy for applying boost potential and $k_L$ is the harmonic constant. LiGaMD3 simulation parameters are derived similarly as in the GaMD algorithm (1, 2, 6-8). When $E$ is set to the lower bound as the system maximum potential energy ($E=V_{max}$), the effective harmonic force constant $k_0$ can be calculated as:

$$k_0 = \min(1.0, k_0') = \min(1.0, \frac{\sigma_0}{\sigma_V} \frac{V_{max}-V_{min}}{V_{max}-V_{avg}}), \tag{7}$$

where $V_{max}$, $V_{min}$, $V_{avg}$ and $\sigma_V$ are the maximum, minimum, average and standard deviation of the boosted system potential energy, and $\sigma_0$ is the user-specified upper limit of the standard deviation of $\Delta V$ (e.g., $10k_B$T) for proper reweighting (9). The harmonic constant is calculated as $k = k_0 \cdot \frac{1}{V_{max}-V_{min}}$ with $0 < k_0 \leq 1$. Alternatively, when the threshold energy $E$ is set to its upper bound $E = V_{min} + \frac{1}{k}$, $k_0$ is set to:

$$k_0 = k_0^{"} \equiv (1 - \frac{\sigma_0}{\sigma_V}) \frac{V_{max}-V_{min}}{V_{avg}-V_{min}}, \tag{8}$$

if $k_0^{"}$ is found to be between 0 and 1. Otherwise, $k_0$ is calculated using Equation (7).

A second boost potential is applied on the remaining nonbonded potential energy of the system to enhance ligand binding as follows:

$$V_D(r) = V_{nb} - V_L(r)$$

$$= V_{PP,nb}(r_P) + V_{PE,nb}(r_{PE}) + V_{LE,nb}(r_{LE}) + V_{EE,nb}(r_E) \tag{9}$$

$$\Delta V_D(r) = \begin{cases} \frac{1}{2} k_D \left( E_D - V_D(r) \right)^2, & V_D(r) < E_D \\ 0, & V_D(r) \geq E_D \end{cases} \tag{10}$$

where $V_D$ is the total system potential energy other than the essential nonbonded ligand potential energy, $E_D$ is the corresponding threshold energy for applying the second boost potential and $k_D$ is the harmonic constant.

In LiGaMD3 (3), a third boost potential $\Delta V_B(r)$ is further applied to the total bonded potential energy of the system $V_B(r)$ as follows:

$$V_B(r) = V_{P,b}(r_P) + V_{L,b}(r_L) + V_{E,b}(r_E) \tag{11}$$

$$\Delta V_B(r) = \begin{cases} \frac{1}{2} k_B \left( E_B - V_B(r) \right)^2, & V_B(r) < E_B \\ 0, & V_B(r) \geq E_B \end{cases} \tag{12}$$

This leads to triple-boost selective LiGaMD3 (3) method with the total boost potential $\Delta V(r) = \Delta V_L(r) + \Delta V_D(r) + \Delta V_B(r)$.

#### Energetic reweighting of LiGaMD3 simulations for free energy calculations

Energetic reweighting (9) of LiGaMD3 simulations is performed by calculating the probability distribution which is defined along a selected reaction coordinate denoted as $p^*(A)$. Given $\Delta V(r)$ as the boost potential for each frame in LiGaMD3 simulations, $p^*(A)$ can be reweighted to recover the canonical ensemble distribution, $p(A)$, as follows:

$$p(A_j) = p^*(A_j)\frac{\langle e^{\beta \Delta V(\vec{r})} \rangle_j}{\sum_{i=1}^{M} \langle p^*(A_i) e^{\beta \Delta V(\vec{r})} \rangle_i},\ j = 1, \ldots, M \tag{13}$$

where $M$ denotes the number of bins, $\beta = k_B T$ and $\langle e^{\beta \Delta V(\vec{r})} \rangle_j$ denotes the ensemble-averaged Boltzmann factor of $\Delta V(\vec{r})$ for the simulation frames observed in the $j^{th}$ bin. In order to reduce the energetic noise, the ensemble-averaged reweighting factor can be approximated using the cumulant expansion:

$$\langle e^{\beta \Delta V(\vec{r})} \rangle = exp\left\{\sum_{k=1}^{\infty} \frac{\beta^k}{k!} C_k\right\} \tag{14}$$

with the first two cumulants defined as:

$$C_1 = \langle \Delta V \rangle \tag{15}$$

$$C_2 = \langle \Delta V^2 \rangle - \langle \Delta V \rangle^2 = \sigma_{\Delta V}^2$$

The boost potential obtained from LiGaMD3 simulations usually follows near-Gaussian distribution. Therefore, cumulant expansion to the second order provides a more accurate reweighting (9). The reweighted free energy $F(A) = -k_B T \ln p(A)$ is denoted as:

$$F(A) = F^*(A) - \sum_{k=1}^{2} \frac{\beta^k}{k!} C_k + F_c \tag{16}$$

where $F^*(A) = -k_B T \ln p^*(A)$ denotes the modified free energy obtained from LiGaMD3 simulation and $F_c$ is a constant.

#### Simulation parameters required for LiGaMD3 simulations using AMBER are defined below:

- **igamd-** This parameter denotes the flag to apply the boost potential

  = 0 (Default, no boost is applied)

  =28 (Triple boost on the ligand essential potential energy, the remaining non-bonded and bonded potential energy of the entire system)

- **iEP, iED and iEB-** This parameter denotes the flag to set the threshold energy $E$.

= 1 (default) set the threshold energy to the lower bound $E = V_{max}$

= 2, set the threshold energy to the upper bound $E = V_{min} + (V_{max} - V_{min})/k_0$

- **sigma0P-** This parameter represents the upper limit of the standard deviation of the first potential boost that allows for accurate reweighting in a triple-boost LiGaMD3 (3) simulation. The default value is 6.0 kcal/mol.
- **sigma0D-** This parameter represents the upper limit of the standard deviation of the second potential boost that allows for accurate reweighting in a triple-boost LiGaMD3 (3) simulation. The default value is 6.0 kcal/mol.
- **sigma0B-** This parameter represents the upper limit of the standard deviation of the third potential boost that allows for accurate reweighting in a triple-boost LiGaMD3 (3) simulation. The default value is 6.0 kcal/mol.
- **timask1-** This parameter specifies the atoms of the peptide in ambmask format. This variable has already been used in AMBER (10), and the default value is an empty string.
- **scmask1-** This parameter specifies the atoms of the peptide that will be described using soft core in ambmask format. This variable has already been used in AMBER, and the default value is an empty string.
- **bgpro2atm-** Start atomic number of the protein region.
- **edpro2atm-** End atomic number of the protein region.

#### System Setup

The cryo-EM structures of Aβ49/46-bound γ-secretase complex (PDBs: 8X52 and 8X53) (11) were used directly as computational models of the Aβ49/46-bound WT systems **(Fig. S14C,D)**.

They were thus set up for the next cleavage step as obtained in the cryo-EM structures (11). For Aβ49, residues 47, 48 and 49 in the β-strand region are located after catalytic residues in PS1, occupying S1’, S2’ and S3’ pockets. For Aβ46, residues 44, 45 and 46 in the β-strand region also occupy these PS1 pockets (11).

To prepare computational models of the Aβ40/42-bound WT γ-secretase complex **(Fig. S14A,B)**, we used the cryo-EM structure of Aβ46-bound γ-secretase (PDB: 8X53) (11) as the starting template. We first deleted the last three residues in the β-strand region of Aβ46 and then computationally mutated every residue in the remaining linker and helix regions of Aβ46 in the Aβ46-bound γ-secretase (PDB: 8X53) (11) to the corresponding Aβ40/42 residue with the mutation function of CHARMM-GUI (12-17) by applying the residue-replacement method (18). In the resulting computational models, the C-terminus of Aβ40 and Aβ42 was thus positioned near the PS1 catalytic aspartates as they would be generated through tripeptide trimming of Aβ43 and Aβ45, respectively. Therefore, residue sequences as obtained from the Guo et al. study (11) for simulations of Aβ49, Aβ46, Aβ42 and Aβ40 include the following:

**Aβ49:** KGAIIGLMVGGVVIATVIVITL

**Aβ46:** VGSNKGAIIGLMVGGVVIATVIV

**Aβ42:** FAEDVGSNKGAIIGLMVGGVVIA

**Aβ40:** AEDVGSNKGAIIGLMVGGVV

The hydrophilic loop that connected TM6a and TM7 and was missing in the cryo-EM structures was not modeled, based on previous studies (19-21). E333A mutation in NCT was computationally generated using the mutation function of CHARMM-GUI (12) for both Aβ40/42-bound $E333A^{NCT}$

γ-secretase systems **(Fig. S14E,F)**. We chose to protonate residue D385 in PS1 to simulate the peptide release based on our previous study (20).

#### Simulation Protocol

The Aβ49/46-bound WT, Aβ40/42-bound WT as well as Aβ40/42-bound $E333A^{NCT}$ γ-secretase complexes were embedded in a palmitoyl-oleoyl-phosphatidyl-choline (POPC) bilayer and solvated in 0.15 M NaCl explicit solvent using CHARMM-GUI webserver (12) **(Fig. S15)**. All heteroatom molecules were removed, and all chain termini were capped with neutral patches (acetyl and methylamide). The C-terminal residue in Aβ peptide was kept neutral ($COOCH_3$/CT3) while the N-terminal residue was kept charged ($NH_3^+$). Longer Aβ peptides such as Aβ49/46-bound WT simulation systems measured ~134×134×169 $Å^3$ and ~108×108×180 $Å^3$ in dimension, containing a total of ~300,000 and ~200,000 atoms with explicit solvent and lipid molecules, respectively while for the shorter Aβ peptides such as Aβ42/40-bound WT simulation systems measured ~108×108×181 $Å^3$ and ~108×108×181 $Å^3$ in dimension, containing a total of ~200,000 and ~200,000 atoms with explicit solvent and lipid molecules, respectively. Aβ42/40-bound $E333A^{NCT}$ mutant systems measured ~134×134×170 $Å^3$ and ~134×134×170 $Å^3$ in dimension, containing a total of ~300,000 and ~300,000 atoms with explicit solvent and lipid molecules, respectively. The CHARMM36m force field parameters (22) were used for the protein, peptides, and lipids. CHARMM-GUI output files and scripts were used with default parameters to prepare the systems for LiGaMD3 simulations (3).

Energy minimization was performed for 5000 steps using a constant number, volume, and temperature (NVT) ensemble at 310 K. Further equilibration was done for 375 ps at 310 K using a constant number, pressure, and temperature (NPT) ensemble. Conventional MD simulations were performed on the systems for 40 ns at 1 atm pressure and 310 K temperature. All-atom LiGaMD3 simulations (3) were performed with a short cMD for 24 ns, LiGaMD3 equilibration for 48 ns and five independent LiGaMD3 production runs for 2000 ns on each system with randomized initial atomic velocities (Except for Aβ40-bound WT, Sim2 was extended up to 2300ns to capture the complete Aβ release). A cutoff distance of 9 Å was used for the van der Waals and short-range electrostatic interactions. Long-range electrostatic interactions were computed with the particle-mesh Ewald summation method (23).

For Aβ40-bound WT and Aβ40-bound $E333A^{NCT}$ γ-secretase complexes, LiGaMD3 equilibration and production simulations (3) were performed with the following parameters (iEP=2, iED=1, iEB=1, $\sigma_{0P}$=6, $\sigma_{0D}$=6 and $\sigma_{0B}$=6) while for all the other systems (Aβ49/46-bound WT, Aβ42-bound WT as well as Aβ42-bound $E333A^{NCT}$), LiGaMD3 equilibration and production simulations (3) were performed with the following parameters (iEP=2, iED=1, iEB=1, $\sigma_{0P}$=10, $\sigma_{0D}$=6 and $\sigma_{0B}$=6). LiGaMD3 (3) production simulation frames were saved every 0.2 ps for analysis. All the LiGaMD3 simulations (3) performed in this study are summarized in **(Table S1)**.

#### Simulation Analysis

Simulation trajectories were analyzed using VMD (24) and CPPTRAJ (25). The root-mean-square deviation (RMSD) of the Aβ peptide relative to the starting conformation was calculated to monitor the Aβ peptide release. The RMSD of the NCT domain and the RMSD of the HL1 as well as TM6a region in PS1 were additionally calculated to characterize the conformational rearrangements upon the Aβ peptide release. The distances between Cγ atoms of catalytic aspartates PS1 residues D257 and D385 and between PS1 residue D385 (atom OD2) and Aβ residues (V46 in Aβ49, T43 in Aβ46, 38 in Aβ42 and 37 in Aβ40) (atom O) were also calculated.

PyReweighting toolkit (9) was applied for free energy calculations for each simulation system. A bin size of 1 Å was used for Aβ RMSD and the number of contacts between the α5 helix in NCT and PS1 while a bin size of 0.5 Å was used for NCT, HL1 and TM6a RMSD as well as for the distance between Aβ residues (V46 in Aβ49, T43 in Aβ46, 38 in Aβ42 and 37 in Aβ40) and PS1 residue D385 and the distance between catalytic aspartates PS1 residues D257 and D385. A cutoff of 100 frames in each bin was used to calculate the two dimensional (2D) potential mean force (PMF) free energy profiles. DPeak clustering algorithm (26) in CPPTRAJ (25) was performed to identify representative poses for low-energy conformational states.

Correlation matrices were calculated using CPPTRAJ (25) to characterize the correlated motions within the γ-secretase complex. The resulting matrices were used to identify regions exhibiting positively or negatively correlated motions and to compare the dynamic behavior of γ-secretase in the different Aβ-bound WT and mutant systems. Root-mean-square fluctuation (RMSF) calculations were also performed to quantify residue-level flexibility throughout the simulations. For RMSF analysis of the γ-secretase complex, individual structural domains were aligned to their corresponding reference structures prior to calculation to minimize contributions from interdomain movements.

To compare the conformational dynamics of the different Aβ-bound systems, ΔRMSF and ΔCorrelation matrices were calculated by considering Aβ49-bound WT as the reference system in which the substrate remained stably bound throughout the simulations and was therefore used as a reference system to examine changes in the protein residue correlations and flexibility. For ΔRMSF analysis, the RMSF value of each residue in the γ-secretase system of interest was subtracted from the corresponding RMSF value in the Aβ49 WT system. Aβ peptide residues were excluded from the RMSF analysis, and the γ-secretase residues were renumbered consistently to allow residue-by-residue comparison. The resulting ΔRMSF values were mapped onto the γ-secretase structure to visualize regions showing increased or decreased flexibility relative to Aβ49-bound WT. Similarly, ΔCorrelation matrices were generated by subtracting the residue-wise dynamic correlation values of the Aβ49-bound WT system from that of each system of interest. Common Aβ peptide residues were also considered along with the γ-secretase residues. ΔCorrelation matrices were used to identify changes in correlated and anticorrelated motions of γ-secretase associated with Aβ peptide release.

### Supporting Table

**Table S1:** Summary of the five 2000ns independent LiGaMD3 simulations performed on the Aβ40-WT, Aβ42-WT, cryo-EM Aβ46-WT and cryo-EM Aβ49-WT γ-secretase complexes, and Aβ40-E333A$^{NCT}$ and Aβ42-E333A$^{NCT}$ mutant γ-secretase complexes (except Sim2 of Aβ40-WT γ-secretase lasted 2300ns).

| **System** | $N_{atoms}$ | **Boost Potential (kcal/mol)** |
| --- | --- | --- |
| **Aβ40-WT** | 199,233 | 171.10 ± 16.23 |
| | | 180.58 ± 17.56 |
| | | 174.16 ± 16.06 |
| | | 181.70 ± 17.04 |
| | | 176.31 ± 18.59 |
| **Aβ42-WT** | 199,368 | 347.17 ± 11.69 |
| | | 340.84 ± 12.94 |
| | | 325.76 ± 23.70 |
| | | 332.27 ± 19.42 |
| | | 337.85 ± 12.18 |
| **cryo-EM Aβ46-WT** | 198,946 | 212.57 ± 12.09 |
| | | 215.60 ± 13.23 |
| | | 212.00 ± 13.00 |
| | | 217.12 ± 11.15 |
| | | 215.27 ± 12.81 |
| **cryo-EM Aβ49-WT** | 287,790 | 233.61 ± 10.89 |
| | | 231.25 ± 11.12 |
| | | 227.01 ± 13.10 |
| | | 222.86 ± 13.45 |
| | | 221.59 ± 12.98 |
| **Aβ40-E333A$^{NCT}$** | 289,532 | 156.54 ± 14.54 |
| | | 163.93 ± 12.26 |
| | | 153.63 ± 10.63 |
| | | 156.68 ± 14.89 |
| | | 154.08 ± 11.33 |
| **Aβ42-E333A$^{NCT}$** | 288,690 | 531.68 ± 16.77 |
| | | 522.19 ± 21.17 |
| | | 534.22 ± 24.20 |
| | | 542.47 ± 15.88 |
| | | 528.97 ± 18.61 |

### Supporting Figures

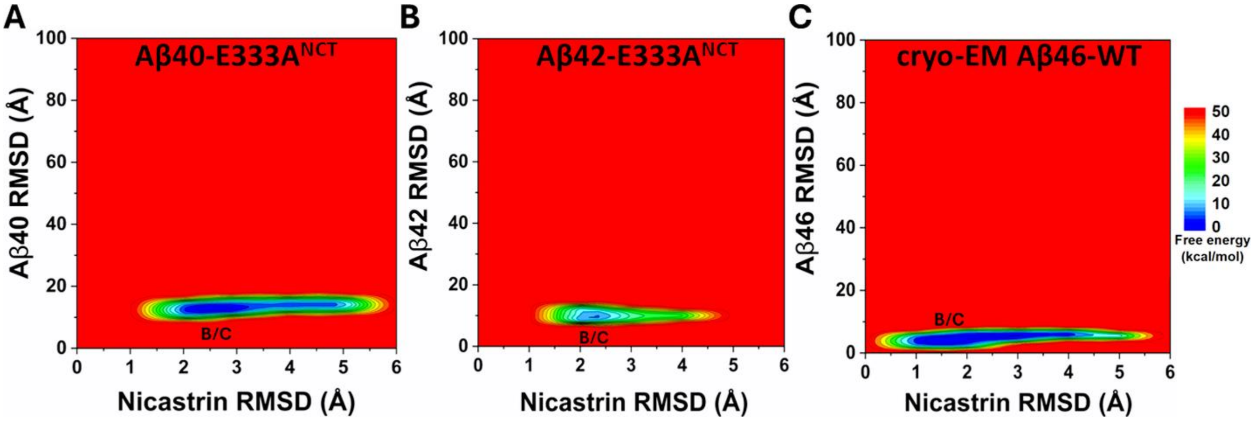


**Figure S1: Free energy profiles characterizing the internal motion of Nicastrin (NCT) and Aβ peptide RMSDs relative to the starting conformations calculated by combining the five LiGaMD3 simulations of the (A)** Aβ40-E333A$^{NCT}$ and **(B)** Aβ42-E333A$^{NCT}$ mutant γ-secretase complex, and **(C)** cryo-EM Aβ46-WT γ-secretase complex. The low-energy state identified is labeled as “Bound/Closed” (B/C). Shorter Aβ peptides were set up with their C-terminus positioned near the PS1 catalytic aspartates as they would be generated through tripeptide trimming of Aβ43 and Aβ45, respectively. The longer Aβ peptides were positioned for tripeptide trimming as obtained in the cryo-EM structures (11).

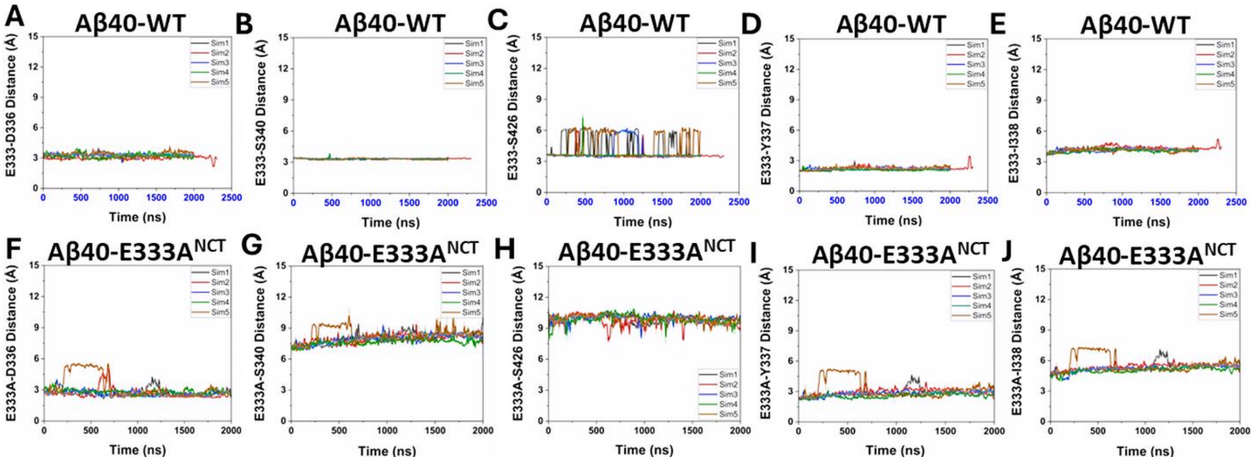


**Figure S2: Time course plots of E333-mediated interactions in the Nicastrin (NCT) pocket during LiGaMD3 simulations of the Aβ40-WT vs. Aβ40-E333A$^{NCT}$ mutant γ-secretase complex.** In the Aβ40-WT **(A–E)**, interactions of E333 with neighboring residues, including S340 and S426, remained largely stable. In contrast, Aβ40-E333A$^{NCT}$ mutant **(F–J)**, showed disruption of the E333A–S340 and E333A–S426 interactions, suggesting that E333A mutation alters the local interaction network in the NCT binding site.

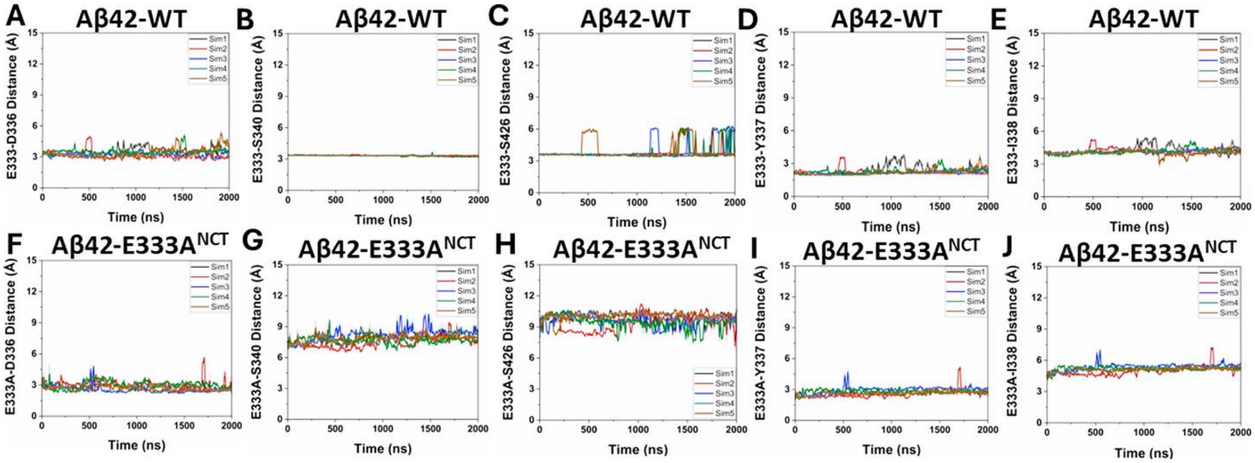


**Figure S3: Time course plots of E333-mediated interactions in the Nicastrin (NCT) pocket during LiGaMD3 simulations of the Aβ42-WT vs. Aβ42-E333A$^{NCT}$ mutant γ-secretase complex.** In the Aβ42-WT **(A–E)**, interactions of E333 with neighboring residues, including S340 and S426, remained largely stable. In contrast, Aβ42-E333A$^{NCT}$ mutant **(F–J)**, showed disruption of the E333A–S340 and E333A–S426 interactions, suggesting that E333A mutation alters the local interaction network in the NCT binding site.

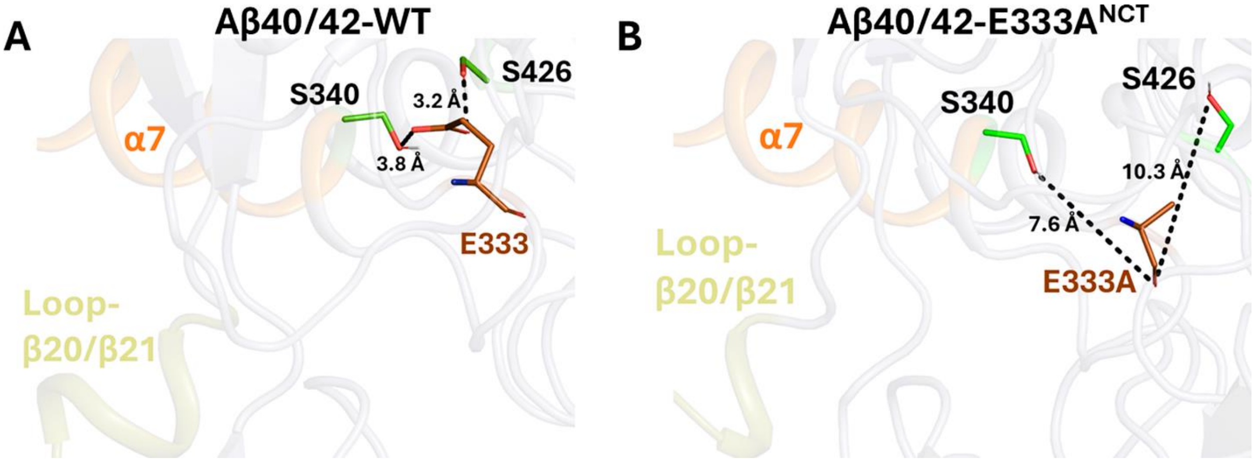


**Figure S4: Structural comparison of Nicastrin (NCT) in the Aβ40/42-WT vs. Aβ40/42-E333A$^{NCT}$ mutant γ-secretase complex. (A)** In the Aβ40/42-WT system, the E333 side chain is interlocked between S340 and S426, forming hydrogen-bond interactions that stabilized the local binding-site network. **(B)** In the Aβ40/42-E333A$^{NCT}$ mutant, substitution of glutamate with alanine abolished the E333 side chain, resulting in the loss of interactions with S340 and S426. The S426 side chain also adopted a flipped orientation relative to the WT structure, indicating local rearrangement of the NCT binding site following the E333A mutation.

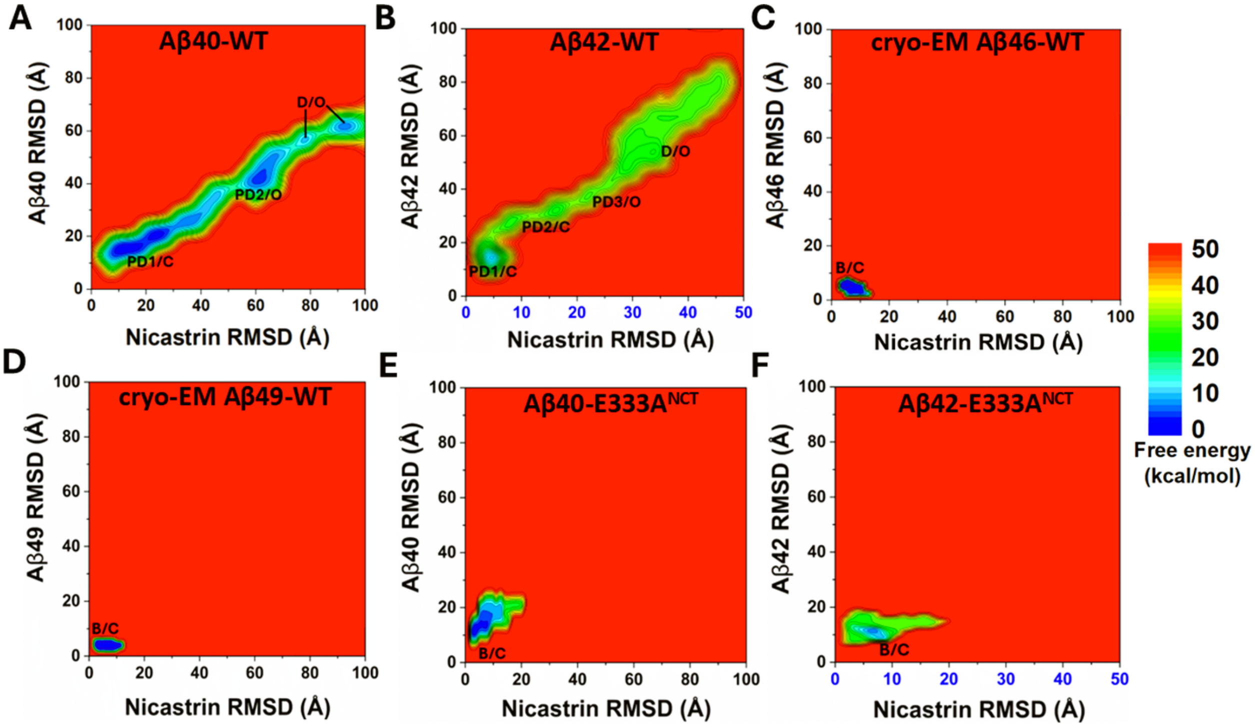


**Figure S5: Free energy profiles of the Nicastrin (NCT) RMSD relative to Presenilin-1 (PS1) and Aβ peptide RMSDs relative to the starting conformations calculated by combining the five LiGaMD3 simulations of the (A)** Aβ40-WT, **(B)** Aβ42-WT, **(C)** cryo-EM Aβ46-WT and **(D)** cryo-EM Aβ49-WT γ-secretase complex, and **(E)** Aβ40-E333A$^{NCT}$ and **(F)** Aβ42-E333A$^{NCT}$ mutant γ-secretase complex. The low-energy states are labeled as “Bound/Closed” (B/C), “Partially Dissociated 1/Closed” (PD1/C), “Partially Dissociated 2/Closed” (PD2/C), “Partially Dissociated 2/Open” (PD2/O), “Partially Dissociated 3/Open” (PD3/O) and “Dissociated/Open” (D/O). Shorter Aβ peptides were set up with their C-terminus positioned near the PS1 catalytic aspartates as they would be generated through tripeptide trimming of Aβ43 and Aβ45, respectively. The longer Aβ peptides were positioned for tripeptide trimming as obtained in the cryo-EM structures (11).

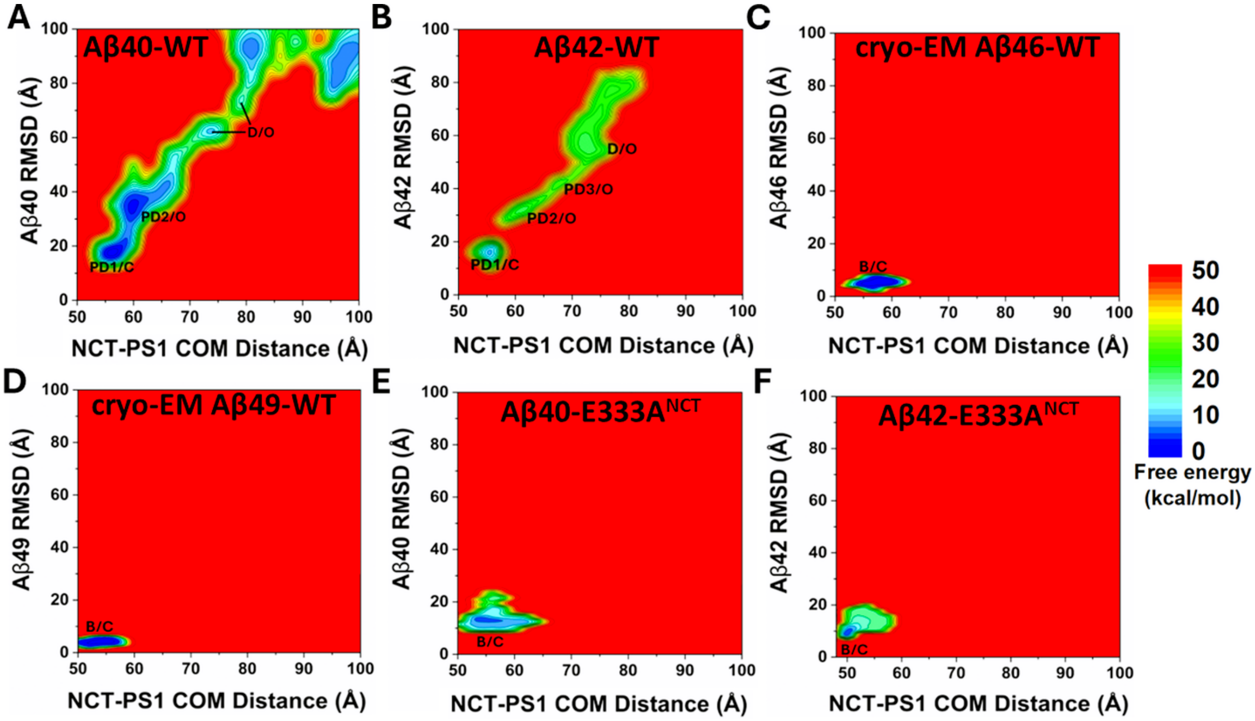


**Figure S6: Free energy profiles of the center of mass (COM) distance between Nicastrin (NCT) and Presenilin-1 (PS1) and Aβ peptide RMSDs relative to the starting conformations calculated by combining the five LiGaMD3 simulations of the (A)** Aβ40-WT, **(B)** Aβ42-WT, **(C)** cryo-EM Aβ46-WT and **(D)** cryo-EM Aβ49-WT γ-secretase complex, and **(E)** Aβ40-E333A$^{NCT}$ and **(F)** Aβ42-E333A$^{NCT}$ mutant γ-secretase complex. The low-energy states are labeled as “Bound/Closed” (B/C), “Partially Dissociated 1/Closed” (PD1/C), “Partially Dissociated 2/Open” (PD2/O), “Partially Dissociated 3/Open” (PD3/O) and “Dissociated/Open” (D/O). Shorter Aβ peptides were set up with their C-terminus positioned near the PS1 catalytic aspartates as they would be generated through tripeptide trimming of Aβ43 and Aβ45, respectively. The longer Aβ peptides were positioned for tripeptide trimming as obtained in the cryo-EM structures (11).

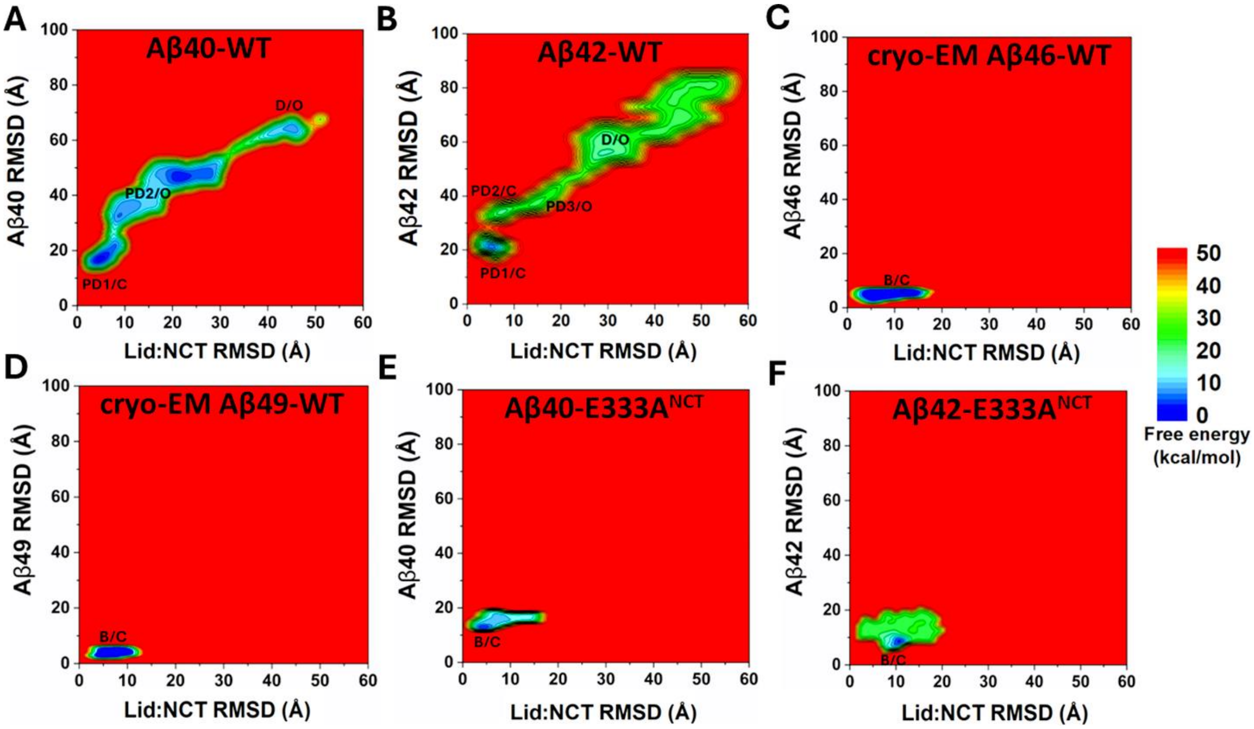


**Figure S7: Free energy profiles of the RMSDs of the Lid connecting the Large and Small Lobes in Nicastrin (NCT) and Aβ peptides relative to the starting conformations calculated by combining the five LiGaMD3 simulations of the (A)** Aβ40-WT, **(B)** Aβ42-WT, **(C)** cryo-EM Aβ46-WT and **(D)** cryo-EM Aβ49-WT γ-secretase complex, and **(E)** Aβ40-E333A$^{NCT}$ and **(F)** Aβ42-E333A$^{NCT}$ mutant γ-secretase complex. The low-energy states are labeled as “Bound/Closed” (B/C), “Partially Dissociated 1/Closed” (PD1/C), “Partially Dissociated 2/Closed” (PD2/C), “Partially Dissociated 2/Open” (PD2/O), “Partially Dissociated 3/Open” (PD3/O) and “Dissociated/Open” (D/O). Shorter Aβ peptides were set up with their C-terminus positioned near the PS1 catalytic aspartates as they would be generated through tripeptide trimming of Aβ43 and Aβ45, respectively. The longer Aβ peptides were positioned for tripeptide trimming as obtained in the cryo-EM structures (11).

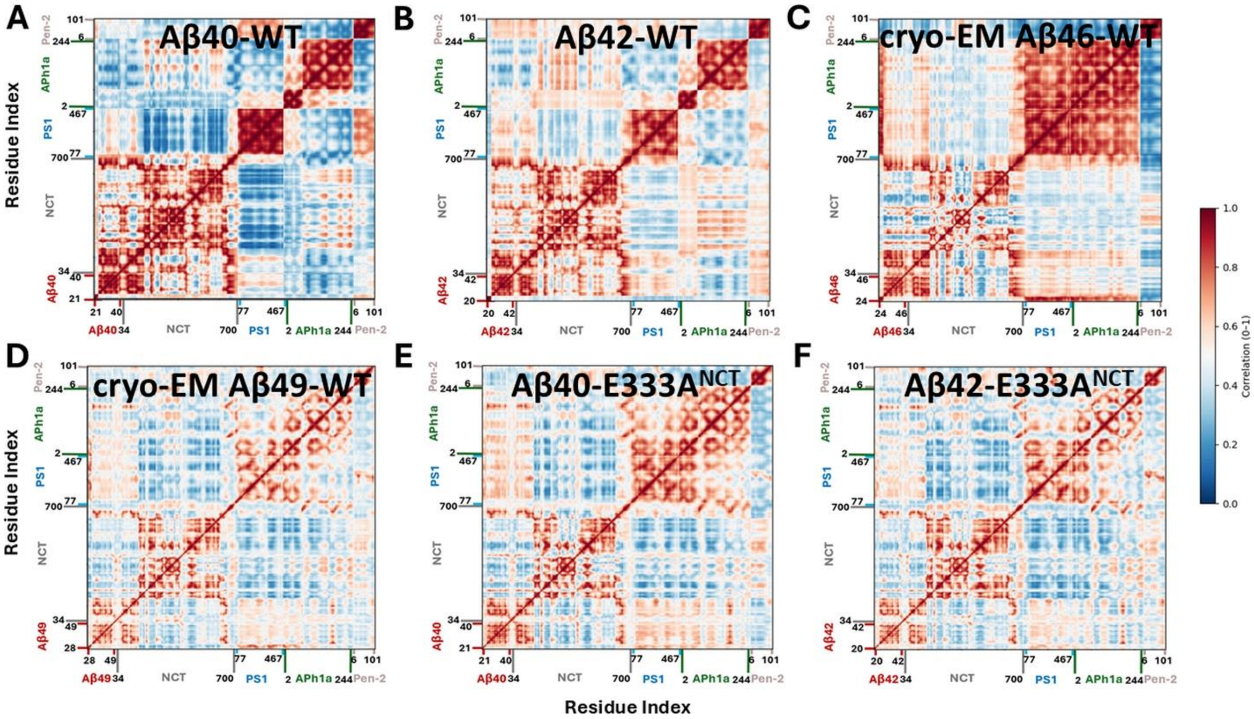


**Figure S8: Correlation matrices of residue motions averaged over five LiGaMD3 simulations of the (A)** Aβ40-WT, **(B)** Aβ42-WT, **(C)** cryo-EM Aβ46-WT and **(D)** cryo-EM Aβ49-WT γ-secretase complex, and **(E)** Aβ40-E333A$^{NCT}$ and **(F)** Aβ42-E333A$^{NCT}$ mutant γ-secretase complex. Increased correlations were observed between the Aβ40/Aβ42 peptides and Nicastrin (NCT) subunit. Shorter Aβ peptides were set up with their C-terminus positioned near the PS1 catalytic aspartates as they would be generated through tripeptide trimming of Aβ43 and Aβ45, respectively. The longer Aβ peptides were positioned for tripeptide trimming as obtained in the cryo-EM structures (11).

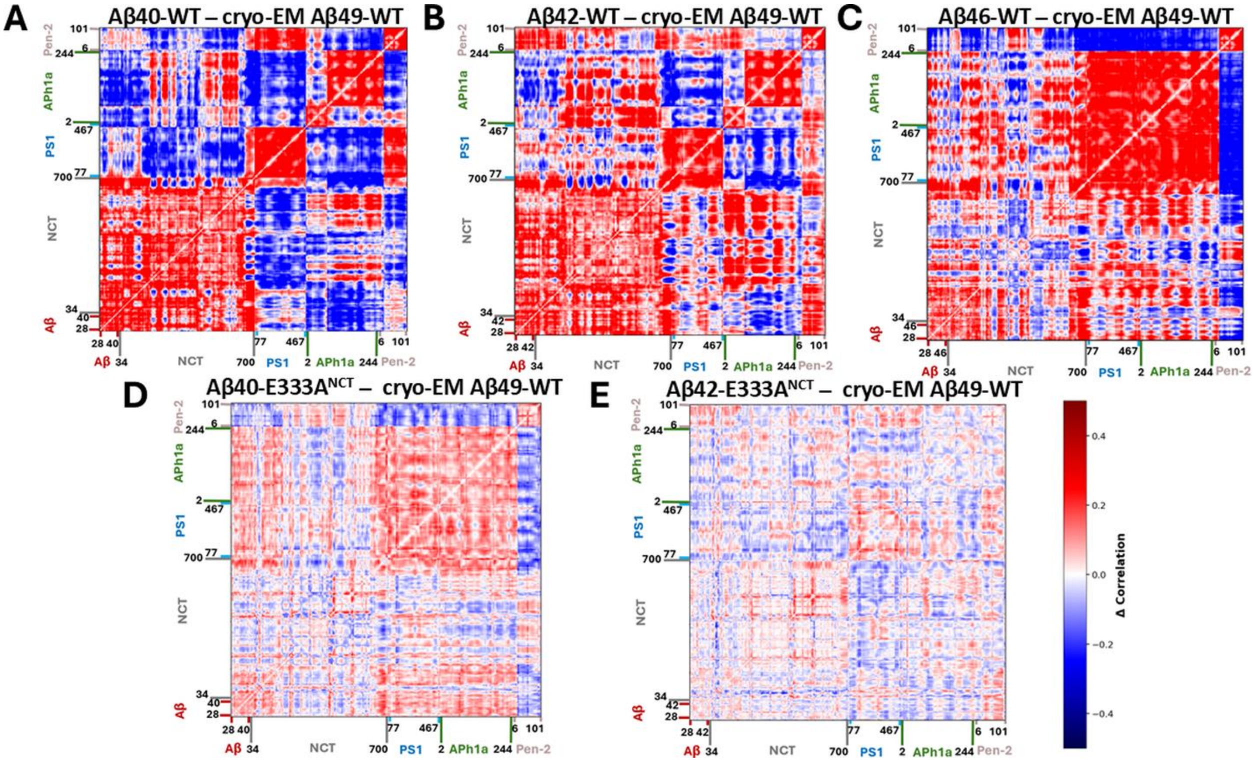


**Figure S9: LiGaMD3 simulations on Aβ40/42-bound WT γ-secretase complex showed overall increased correlation between Aβ40/42 peptides and Nicastrin (NCT).** Correlation matrices were calculated for the common Aβ peptide residues and the γ-secretase complex by averaging the correlation values from individual simulations on each system. Changes in correlation values (ΔCorrelation) were calculated by subtracting the averaged correlation values of the cryo-EM Aβ49-WT γ-secretase complex from those of the **(A)** Aβ40-WT, **(B)** Aβ42-WT and **(C)** cryo-EM Aβ46-WT γ-secretase complexes, and **(D)** Aβ40-E333A$^{NCT}$ and **(E)** Aβ42-E333A$^{NCT}$ mutant γ-secretase complexes. Shorter Aβ peptides were set up with their C-terminus positioned near the PS1 catalytic aspartates as they would be generated through tripeptide trimming of Aβ43 and Aβ45, respectively. The longer Aβ peptides were positioned for tripeptide trimming as obtained in the cryo-EM structures (11).

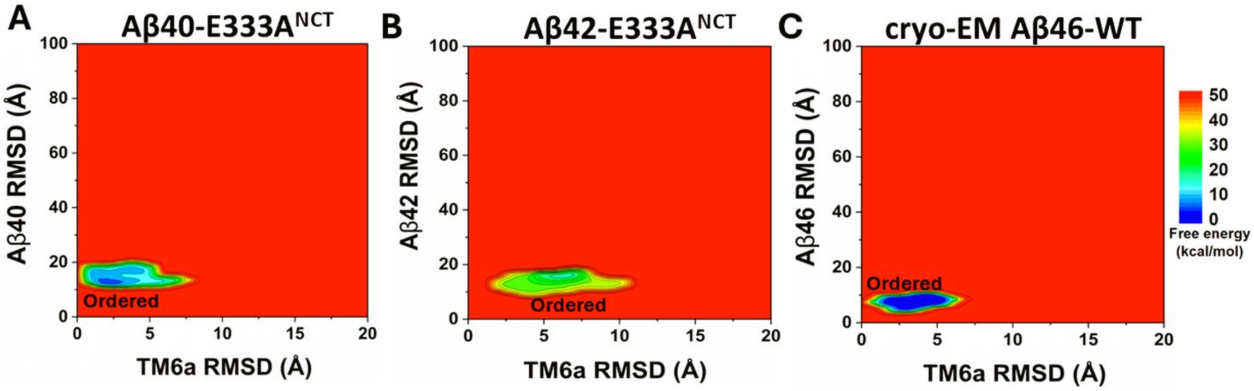


**Figure S10: Free energy profiles of the RMSDs of the TM6a helix in PS1 and Aβ peptides relative to the starting conformations calculated by combining the five LiGaMD3 simulations of the (A)** Aβ40-E333A$^{NCT}$ and **(B)** Aβ42-E333A$^{NCT}$ mutant γ-secretase complex and **(C)** cryo-EM Aβ46-WT γ-secretase complex. One low-energy state identified is labeled as “Ordered”. Shorter Aβ peptides were set up with their C-terminus positioned near the PS1 catalytic aspartates as they would be generated through tripeptide trimming of Aβ43 and Aβ45, respectively. The longer Aβ peptides were positioned for tripeptide trimming as obtained in the cryo-EM structures (11).

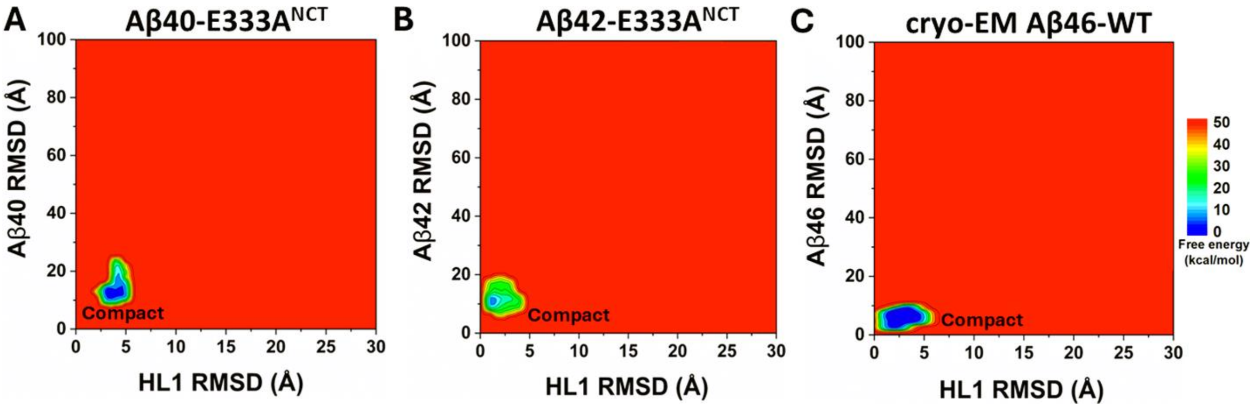


**Figure S11: Free energy profiles of the RMSDs of the extracellular loop (HL1) in PS1 and Aβ peptides relative to the starting conformations calculated by combining the five LiGaMD3 simulations of the (A)** Aβ40-E333A$^{NCT}$ and **(B)** Aβ42-E333A$^{NCT}$ mutant γ-secretase complex and **(C)** cryo-EM Aβ46-WT γ-secretase complex. One low-energy state identified is labeled as “Compact”. Shorter Aβ peptides were set up with their C-terminus positioned near the PS1 catalytic aspartates as they would be generated through tripeptide trimming of Aβ43 and Aβ45, respectively. The longer Aβ peptides were positioned for tripeptide trimming as obtained in the cryo-EM structures (11).

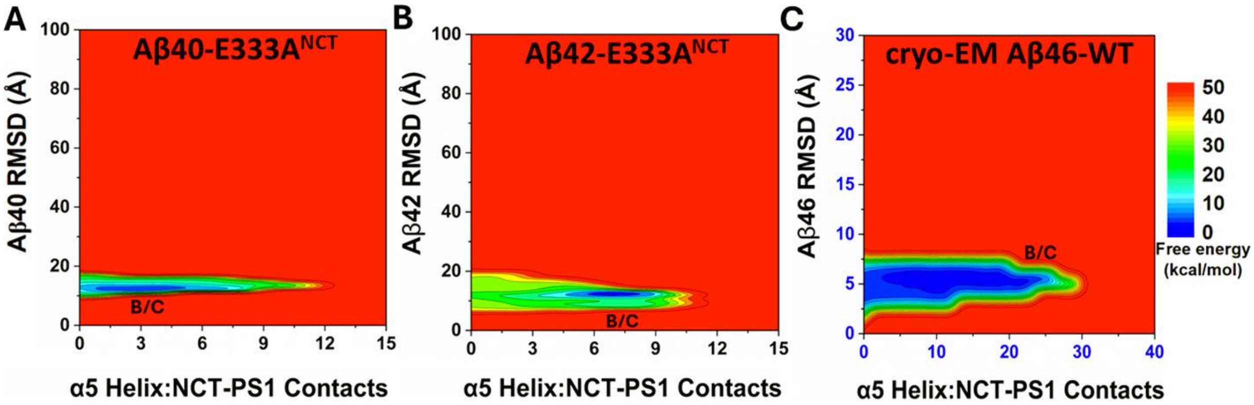


**Figure S12: Free energy profiles regarding the number of contacts between the *α5* helix in NCT and PS1 and Aβ peptide RMSDs relative to the starting conformations calculated by combining the five LiGaMD3 simulations of the (A)** Aβ40-E333A$^{NCT}$ and **(B)** Aβ42-E333A$^{NCT}$ mutant γ-secretase complex and **(C)** cryo-EM Aβ46-WT γ-secretase complex. The low-energy state identified is labeled as “Bound/Closed” (B/C). Shorter Aβ peptides are setup with their C-terminal carboxylate groups positioned near the catalytic aspartates in presenilin-1 as they would be immediately upon their formation through tripeptide trimming from Aβ43 and Aβ45, respectively while the longer Aβ peptides are positioned for tripeptide trimming as observed in the cryo-EM structures (11). Shorter Aβ peptides were set up with their C-terminus positioned near the PS1 catalytic aspartates as they would be generated through tripeptide trimming of Aβ43 and Aβ45, respectively. The longer Aβ peptides were positioned for tripeptide trimming as obtained in the cryo-EM structures (11).

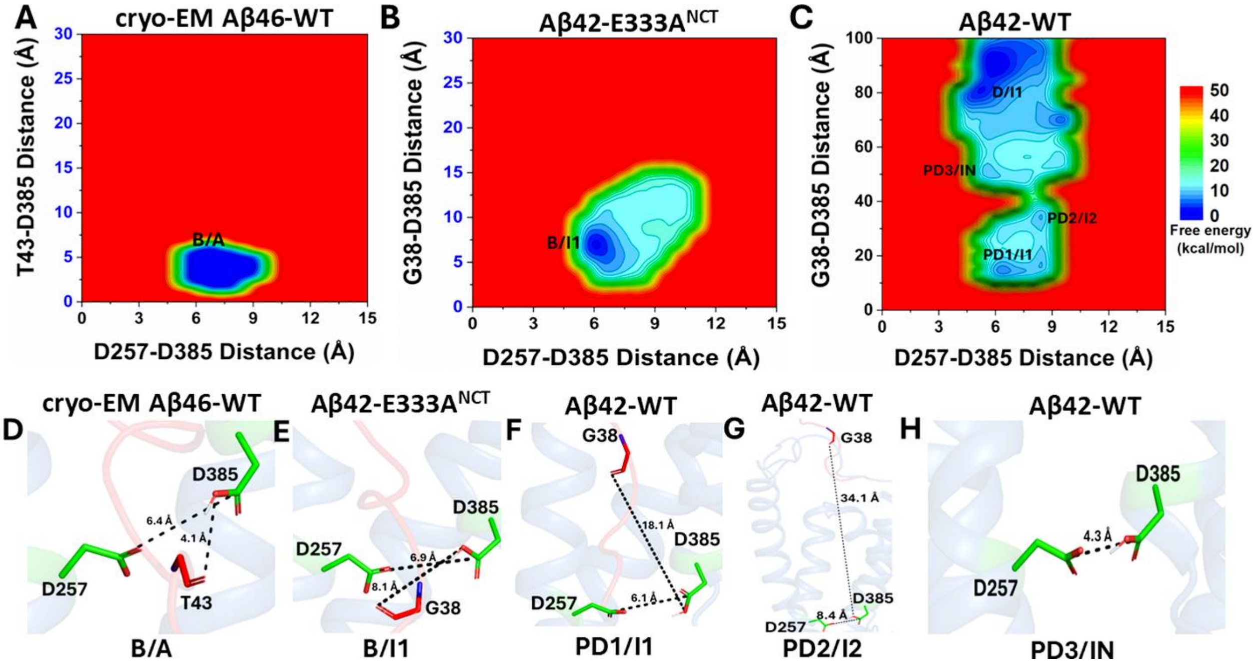


**Figure S13: Free energy profiles of the distance between Presenilin-1 (PS1) residues D257 (atom Cγ) and D385 (atom Cγ) and distance between PS1 residue D385 (protonated oxygen) and Aβ peptide residue of the (A)** T43 (carbonyl oxygen) in the cryo-EM Aβ46-WT γ-secretase complex, **(B)** G38 (carbonyl oxygen) in the Aβ42-E333A$^{NCT}$ mutant γ-secretase complex and **(C)** G38 (carbonyl oxygen) in the Aβ42-WT γ-secretase complex. The low-energy conformational states are labeled “Bound/Active” (B/A), “Bound/Intermediate 1” (B/I1), “Partially Dissociated 1/Intermediate 1” (PD1/I1), “Partially Dissociated 2/Intermediate 2” (PD2/I2), “Partially Dissociated 3/Inhibited” (PD3/IN) and “Dissociated/Intermediate 1” (D/I1). **(D)** The B/A state, for which the distance between PS1 residues D257 and D385 is ~6.4 Å, and the distance between PS1 residue D385 and Aβ46 residue T43 is ~4.1 Å. **(E)** The B/I1 state, for which the distance between PS1 residues D257 and D385 is ~6.9 Å, and the distance between PS1 residue D385 and Aβ42 residue G38 is ~8.1 Å. **(F)** The PD1/I1 state, for which the distance between PS1 residues D257 and D385 is ~6.1 Å, and the distance between PS1 residue D385 and Aβ42 residue G38 is ~18.1 Å. **(G)** The PD2/I2 state, for which the distance between PS1 residues D257 and D385 is

~8.4 Å, and the distance between PS1 residue D385 and Aβ42 residue G38 is ~34.1 Å and **(H)** The PD3/IN state, for which the distance between PS1 residues D257 and D385 is ~4.3 Å. Shorter Aβ peptides were set up with their C-terminus positioned near the PS1 catalytic aspartates as they would be generated through tripeptide trimming of Aβ43 and Aβ45, respectively. The longer Aβ peptides were positioned for tripeptide trimming as obtained in the cryo-EM structures (11).

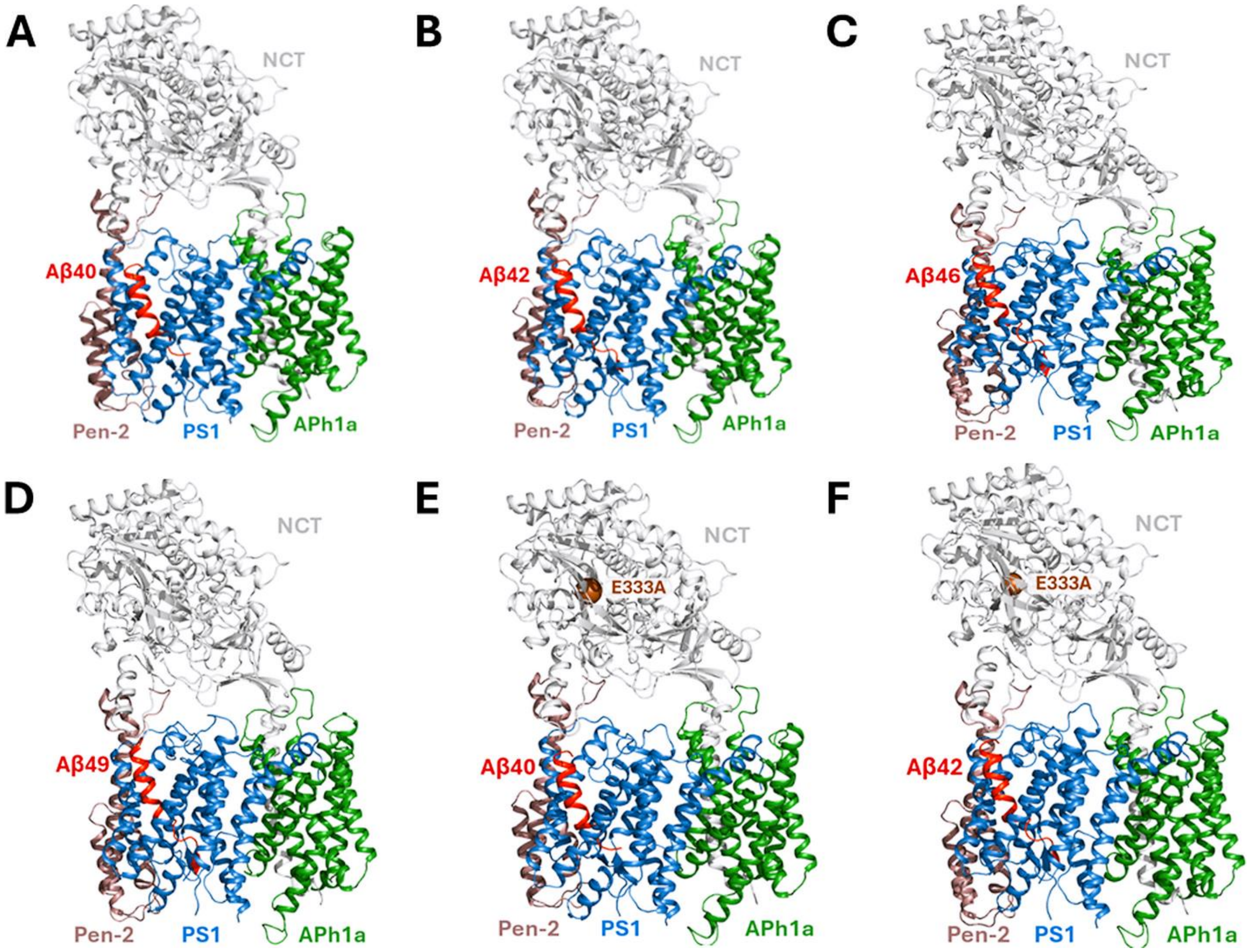


**Figure S14: Computational models of the wildtype (WT) γ-secretase complex bound by different Aβ peptides (A)** Aβ40, **(B)** Aβ42, **(C)** cryo-EM Aβ46 and **(D)** cryo-EM Aβ49. **Computational models of the γ-secretase complex with E333A mutation in the NCT subunit ($E333A^{NCT}$) bound by different Aβ peptides (E)** Aβ40 and **(F)** Aβ42. Shorter Aβ peptides were set up with their C-terminus positioned near the PS1 catalytic aspartates as they would be generated through tripeptide trimming of Aβ43 and Aβ45, respectively. The longer Aβ peptides were positioned for tripeptide trimming as obtained in the cryo-EM structures (11).

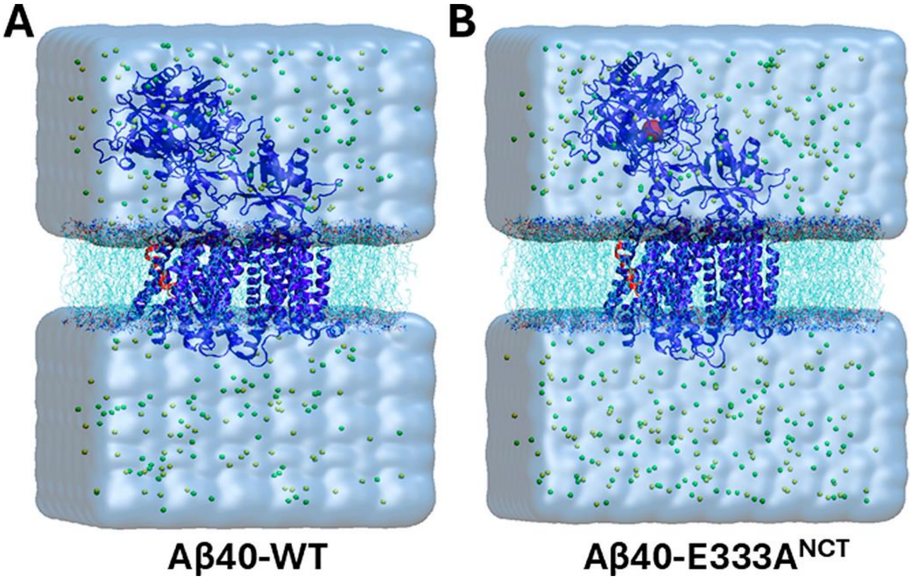


**Figure S15: Example simulation systems of the γ-secretase complex bound by Aβ peptides.** Simulation system of the **(A)** Aβ40-bound WT γ-secretase complex and **(B)** Aβ40-bound E333A$^{NCT}$ mutant γ-secretase complex embedded in a palmitoyl-oleoyl-phosphatidyl-choline (POPC) lipid bilayer (cyan sticks) solvated in 0.15 M NaCl solution.

### Supporting Movies

**Movie S1**: Representative simulation movie of Aβ40-bound WT γ-secretase complex. PS1 is shown as blue cartoon, NCT is shown as grey cartoon (α5 helix is shown as purple cartoon, Loop connecting β20/β21 is shown as green cartoon and α7 helix is shown as orange cartoon), and Aβ40 peptide is shown as red cartoon.

Aβ40 dissociation occurs through a stepwise process. In the first step, the Aβ40 peptide undergoes unwinding of its secondary structural elements, transitioning into a more extended loop-like conformation. During this transition, the N-terminal region of Aβ40 becomes anchored to the α5 helix of NCT, while its C-terminal region remains associated with the PS1 subunit. In the second step, outward movement of the NCT α5 helix facilitates the “pulling out” of the Aβ40 peptide away from the PS1 binding site and promoting its stabilization at a metastable binding site on NCT. Finally, further opening of the NCT subunit allows Aβ40 to dissociate from NCT and exit the γ-secretase complex.

**Movie S2**: Representative simulation movie of Aβ42-bound WT γ-secretase complex. PS1 is shown as blue cartoon, NCT is shown as grey cartoon (α5 helix is shown as purple cartoon, Loop connecting β20/β21 is shown as green cartoon and α7 helix is shown as orange cartoon), and Aβ42 peptide is shown as red cartoon.

Aβ42 dissociation proceeds through a stepwise mechanism, similar to that observed for Aβ40. In the first step, the Aβ42 peptide undergoes unwinding of its secondary structural elements, transitioning into a more extended, loop-like conformation. During this transition, the N-terminal region of Aβ42 becomes anchored to the α5 helix of NCT, while its C-terminal region remains associated with the PS1 subunit. In the second step, the peptide moves further towards the NCT binding site while remaining anchored to the HL1 loop of PS1. In the third step, outward movement of the NCT α5 helix facilitates the “pulling out” of Aβ42 from the PS1 binding site, promoting its stabilization at a metastable binding site within NCT. Finally, further opening of the NCT subunit facilitates the release of Aβ42 from this metastable site, allowing the peptide to dissociate from the γ-secretase complex.

**Movie S3**: Representative simulation movie of Aβ40-bound $E333A^{NCT}$ mutant γ-secretase complex. PS1 is shown as blue cartoon, NCT is shown as grey cartoon (α5 helix is shown as purple cartoon, Loop connecting β20/β21 is shown as green cartoon, α7 helix is shown as orange cartoon and E333A residue is shown as brown sphere), and Aβ40 peptide is shown as red cartoon.

In the $E333A^{NCT}$ mutant simulations, the shorter Aβ peptides did not undergo dissociation from the γ-secretase complex. No outward movement of the NCT α5 helix was observed, preventing the subsequent “pulling out” of Aβ40 from the PS1 binding site. Furthermore, the NCT subunit did not exhibit the opening required for the peptide release.

**Movie S4**: Representative simulation movie of cryo-EM Aβ49-bound WT γ-secretase complex. PS1 is shown as blue cartoon, NCT is shown as grey cartoon (α5 helix is shown as purple cartoon, Loop connecting β20/β21 is shown as green cartoon and α7 helix is shown as orange cartoon), and Aβ49 peptide is shown as red cartoon.

LiGaMD3 simulations were also performed on the cryo-EM structures of Aβ46/49-bound γ-secretase complex (11) which are positioned and setup for subsequent tripeptide trimming. As these longer Aβ peptides start out deep in the active site, they remained bound within the presenilin-1 subunit in the wildtype γ-secretase to undergo subsequent tripeptide trimming.
